# Surface-Aware Deep Learning of Hydration Thermodynamics Across Antibody Conformations

**DOI:** 10.64898/2026.12.12.773618

**Authors:** Naryeong Kim, Skanda Sastry, Seungwoo Kim, Michael Kim

## Abstract

Solvent structure and thermodynamics fundamentally shape protein recognition, yet characterizing these properties across conformational ensembles remains computationally expensive. Grid Inhomogeneous Solvation Theory (GIST) computes voxel-wise solvation thermodynamics from explicit-solvent molecular dynamics, but its cost prevents high-throughput use across diverse conformers. Deep learning approaches such as DeepGIST predict these fields directly from static structures, but the dominance of bulk water voxels in the training grid limits their sensitivity to subtle hydration differences near the solute surface. We therefore introduce a surface-aware training strategy for a DeepGIST-derived 3D U-Net, using geometry-defined surface-shell supervision. We assembled 1,260 conformers from 126 antibody Fv structures, combining five constant-pH MD (CpHMD) conformers per antibody with five GaMD conformers per antibody generated in this work, and computed target GIST fields from 100 ns solute-restrained trajectories. Confining supervision to a 1–10 Å shell around the solute surface raised absolute free-energy (ΔG) Pearson correlation from 0.813 ± 0.013 with full-grid training to 0.880 ± 0.005 on 13 evaluation antibodies. To test sensitivity to hydration changes between highly similar conformers, we isolated the subtle variations unique to each conformer by mathematically subtracting each antibody’s average hydration field across conformers. When predicting the resulting conformer-driven hydration patterns, surface supervision improved the Pearson correlation from 0.845 ± 0.005 (full-grid baseline) to 0.906 ± 0.003. Furthermore, without any retraining, this predictive accuracy extended to 67 additional protein structures (r = 0.863 ± 0.007), demonstrating that absolute, structure-conditioned hydration-field prediction transfers beyond the antibody training domain. Together, these results provide a scalable framework for predicting conformer-resolved protein hydration thermodynamics.

## 1. Introduction

Solvent fundamentally dictates biomolecular behavior, mediating protein recognition, conformational stability, and macromolecular association. ^1–6^ Beyond driving ligand binding affinity through the displacement of structured water, the specific hydration landscape governs critical therapeutic developability metrics, including solubility, viscosity, and aggregation propensity.^7–11^ Grid Inhomogeneous Solvation Theory (GIST) maps these spatially resolved environments by estimating solvent density alongside energetic and entropic contributions from explicit-solvent molecular dynamics (MD).^12–19^ The resulting thermodynamic fields resolve local hydration environments that are invisible to purely sequence- or surface-area-based hydrophobicity metrics, enabling precise analyses of binding-site solvation and protein-surface interactions.^17,20,21^ However, obtaining these fields requires extensive solvent sampling around a restrained protein conformation and rigorous analysis of the resulting trajectory. Repeating this calculation across large conformational ensembles scales the reference-generation cost linearly with the number of independently simulated conformers, even when accelerated GIST implementations are available.^22^

Deep-learning methods have recently bypassed the need for costly molecular dynamics trajectories by predicting hydration properties directly from molecular structure.^23–25^ For example, DeepGIST demonstrated that 3D U-Nets can successfully predict whole-protein thermodynamic fields, establishing a strong architectural foundation that facilitates rapid evaluations across diverse conformational states. ^26^ However, moving from isolated static structures to conformer-resolved data exposes two unresolved challenges. First, while isolating functionally vital surface water from bulk solvent is a general challenge for these models, this spatial imbalance becomes critically restrictive for conformers, where subtle hydration differences between states can easily be drowned out by the vast volume of shared, invariant bulk solvent.^27^ Second, how do we evaluate whether a model is actually capturing conformation-dependent hydration changes, rather than simply reproducing the shared thermodynamic baseline of the ensemble?

Antibody variable fragments (Fv) provide a highly relevant system for developing and evaluating conformer-resolved hydration prediction. Conserved immunoglobulin frameworks support diverse complementarity-determining regions (CDRs), where dynamic rearrangements of loops and side chains continuously alter the local environments presented to water.^28^ Previous biophysical and GIST analyses have established that apparent antibody hydrophobicity is highly sensitive to the starting structure, conformational sampling, and protonation-state sampling.^29^ A single static hydration map can therefore obscure critical differences among accessible structures of the same antibody, potentially masking the specific hydration patterns required for antigen engagement or transiently exposed patches that drive self-association.^30,31^ To be an effective computational surrogate, the model must be sensitive enough to capture these subtle, conformation-driven variations, rather than reproduce the average hydration profile of the protein across its conformers. Achieving this sensitivity requires solving the two aforementioned methodological challenges.

The first challenge concerns the spatial definition of the learning task. Because a hydration grid is dominated by bulk-like solvent, its regions contribute unequally to the thermodynamic signal sought from the model. While existing approaches filter these regions using statistical tolerances derived from bulk fluctuations,^26^ this creates a severe limitation for conformers, where subtle, conformation-driven changes can fall below statistical thresholds or be masked by sampling noise. A more robust solution therefore separates spatial geometry from thermodynamic labels. Geometrically defining a near-surface shell based on molecular structure provides a consistent, atom-anchored frame. This explicitly restricts the learning task to biophysically relevant regions, ensuring that even transient shifts to bulk-like states are tracked and not discarded.

The second challenge concerns evaluating conformer-specific predictions. Standard metrics calculated on absolute thermodynamic fields can be highly deceptive for conformers. Because persistent macroscopic geometry heavily dominates the grid, a model can achieve a favorable absolute-field score even when its response to local conformational changes is inaccurate. To isolate true structural variance, an effective evaluation framework must mathematically remove the shared mean field across matched conformers. This conformer-centered benchmark tests whether predicted hydration changes actually track the thermodynamic consequences of local conformational shifts, moving beyond agreement with a static baseline.

In this work, we address these spatial and evaluative challenges through two contributions: a geometric-shell training strategy and a matched-conformer reference and evaluation framework. We assembled 1,260 conformers from 126 starting Fv structures and generated their corresponding target thermodynamic fields. Rather than relying on statistical bulk thresholds, we utilized molecular signed-distance fields to restrict deep-learning supervision exclusively to a 1–10 Å near-surface shell. To evaluate generalization rigorously, antibody-level partitioning keeps all conformers of a given antibody together. Controlled experiments confirm the necessity of this spatial focus, while a conformer-specific benchmark proves the model captures hydration changes driven by local structural shifts within antibody conformers. Finally, joint thermodynamic outputs, evaluation on 67 additional diverse monomeric structures, and sensitivity analyses establish the robustness, scalability, and broad physical applicability of the approach.

## 2. Materials and Methods

### 2.1. Antibody structures and dataset

The starting collection is a set of 126 antibody Fv structures, including 49 experimentally determined structures and 77 homology models. The antibody collection derives from the clinical-stage landscape described by Jain et al.,^32^ and the structural inputs and constant-pH MD (CpHMD) conformers were supplied by the Waibl group at the University of Innsbruck. Five CpHMD-derived conformers were provided for each antibody. Gaussian-accelerated MD (GaMD) was performed independently in this study to obtain five additional conformers per antibody.^33^ This resulted in 1,260 conformations.

### 2.2. Molecular dynamics and conformer selection

Structures used for simulations performed in this work were parameterized with the Amber ff14SB protein force field and solvated in TIP3P water in a truncated octahedral box with a 10 Å buffer.^34,35^ Two minimization stages included 10,000 cycles each, equally divided between steepest descent and conjugate gradient. Non-water atoms were restrained at 100 kcal mol⁻¹ Å⁻² in the first stage, and backbone Cα, C, and N atoms at 10 kcal mol⁻¹ Å⁻² in the second. Systems were heated from 100 to 300 K over 1 ns under NVT conditions with a 1 fs time step and backbone restraints. NPT equilibration with a Berendsen barostat progressively reduced restraints, followed by an unrestrained 8 ns NVT stage. Temperature control used Langevin dynamics with a collision frequency of 2.0 ps⁻¹; bonds involving hydrogen were constrained, the nonbonded cutoff was 8 Å, and equilibration coordinates were saved every 2 ps.

GaMD used the dual-boost implementation in pmemd.cuda, with boosts on both dihedral and total potential energy (igamd=3).^33^ The upper bound on the standard deviation of each boost (sigma0P, sigma0D) was 6.0 kcal mol⁻¹. Production comprised 100,000,000 steps at 2 fs, corresponding to 200 ns at 300 K under NVT conditions. Coordinates and boost values were recorded every 20 ps. Conventional and boost-update stages preceded production; their system-size-dependent averaging intervals and exact durations require the run-level specifications identified in Supporting Information Section S1.

Imaged trajectories were clustered by Cα root-mean-square deviation using average-linkage hierarchical clustering, a 3.0 Å cutoff, at most 100 clusters, and a sieve factor of 100. Cluster populations were reweighted using a second-order cumulant expansion of the GaMD boost^33^:

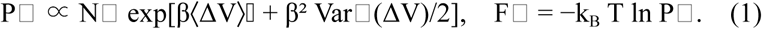

Here, N◻ is the sampled cluster population and β = 1/(k_B_ T). Clusters containing fewer than 10 frames were excluded from ranking, and five low-free-energy clusters satisfying the stated 20 kcal mol⁻¹ cutoff were selected. These structures and the supplied CpHMD conformers define a conformational reference collection, not a common population-weighted equilibrium ensemble across sampling methods.

### 2.3. Restrained-solvent simulations and GIST fields

Conformers came from two sources: constant-pH MD (Waibl et al.) and Gaussian-accelerated MD generated in this work (Supporting Information Section S1). Both were treated identically downstream: each selected conformer was re-simulated with a 100 ns solute-restrained, explicit-solvent trajectory (NVT at 300 K, 8 Å cutoff, SHAKE; harmonic restraints of 100 kcal·mol⁻¹·Å⁻² on the solute), saving 50,000 frames at 2 ps, and hydration fields were computed from these trajectories under PME-GIST. The electrostatic treatment is therefore identical (PME) for both sources at the field-computation stage; the sources differ only in conformer generation. Imaged, solute-centered trajectories were analyzed on a 192 × 192 × 192 grid with 0.5 Å spacing, corresponding to a nominal 96 Å box and a voxel volume of 0.125 Å³. GIST calculations used a reference TIP3P water density of 0.03287 Å⁻³, a reference temperature of 300 K, and particle-mesh Ewald electrostatics.

The learning targets follow the water-attribution convention recorded in the label-generation pipeline:

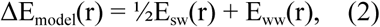

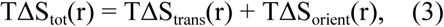

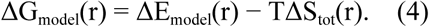

Per-channel target definitions, raw CPPTRAJ^36^ columns, normalization, and units are given in Supporting Information. These learning targets represent specific attribution conventions integrated per-voxel (kcal mol⁻¹) rather than fundamental thermodynamic identities or continuous volumetric densities. Furthermore, although figures conventionally denote the free-energy field as ΔG_model, constant-volume GIST formally computes a Helmholtz free energy (A), meaning accurate numerical comparison with other software requires strict matching of component definitions, volume normalizations, entropy signs, and bulk references. The total entropy in Equation 3 reflects first-order translational + orientational entropy (TΔS_to); higher-order solvent correlations are not included.

**Figure 1.**
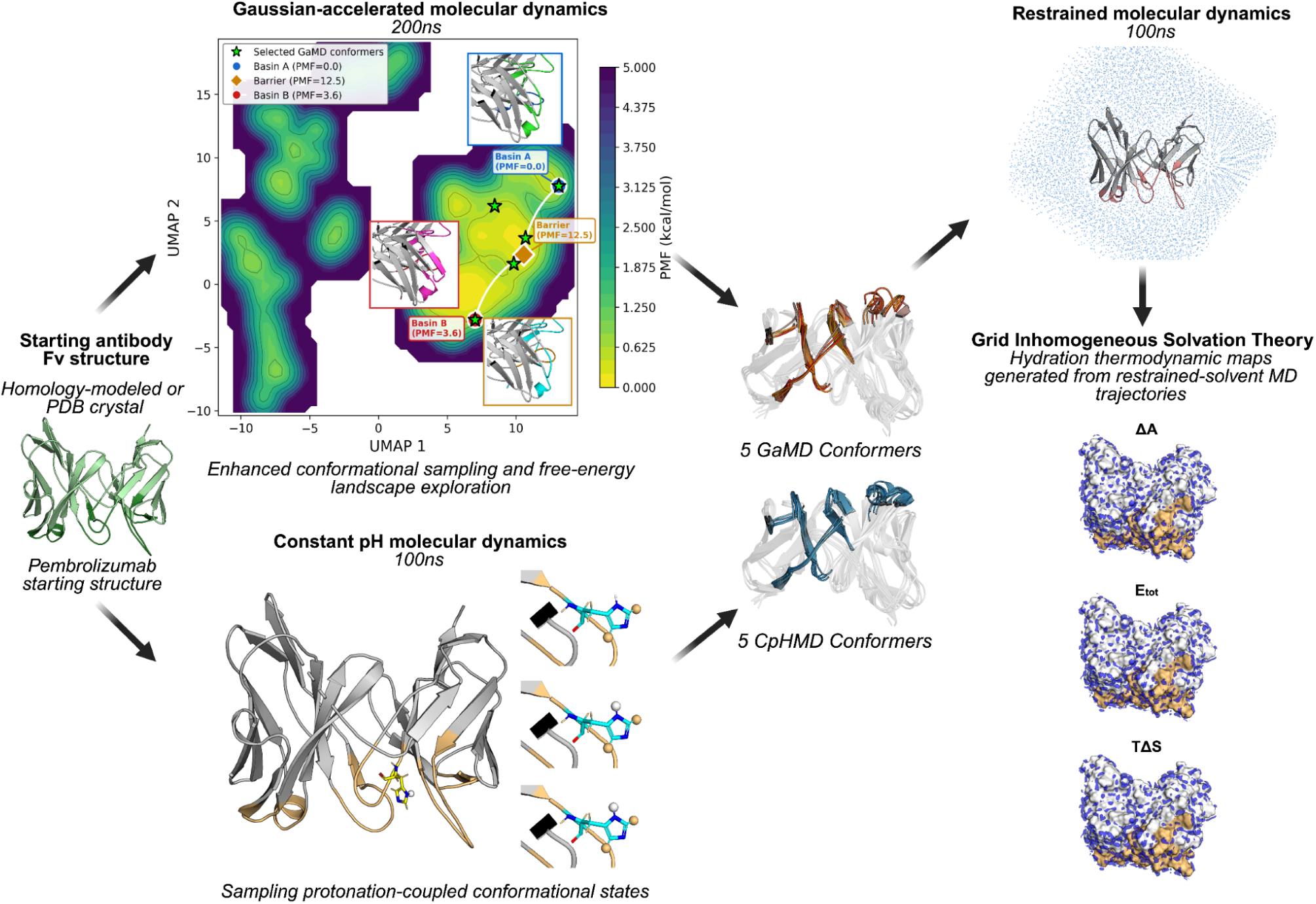
Conformer-resolved generation of GIST reference fields. The workflow depicts a starting antibody Fv structure obtained from homology modeling or crystallography, illustrated with pembrolizumab, followed by GaMD and CpHMD sampling. The displayed sampling durations are 200 ns and 100 ns, respectively. Five selected conformers from each route provide structures for separate 100 ns restrained-solute MD simulations and subsequent GIST analysis. Representative free-energy, energetic, and entropic map renderings are shown at right. The reduced-coordinate GaMD landscape, structural insets, and protonation-state illustrations depict the two routes used to construct the reference collection; they do not establish a shared equilibrium population distribution across routes. This artwork depicts reference generation, not shell-based network training. Surface geometry, reference-derived support, training-window selection, and the supervised loss are defined separately in Section 2.6.

### 2.4. Antibody-level partitioning

All conformers from a given antibody were assigned to the same partition. Representative sequences were extracted from the structural inputs, globally aligned, and projected onto a common reference alignment. Low-conservation segments were used to define CDR-like positions with a conservation threshold of 0.7 and a minimum segment length of three residues. Sequence identities were then computed separately over CDR-like and framework positions. These positions are an operational alignment-based definition rather than a standard antibody numbering scheme.

The reported models used average-linkage clustering on CDR-focused sequence distance at a nominal 40% identity threshold, followed by farthest-first selection of evaluation clusters. The resulting split contained 109 training and 13 evaluation antibodies. The measured maximum nearest-training CDR identity in the evaluation set was 52.7%, and mean nearest-training framework identity was 77.9%, compared with 90.0% for a random antibody-level split. Thus, the nominal clustering threshold is not a strict pairwise identity ceiling. Only this partition was used for the reported training experiments.

The 13-antibody partition was excluded from weight optimization and was also used for checkpoint selection. It is therefore a held-out validation/evaluation partition, not an independent test set. To separate checkpoint selection from final scoring, we additionally performed a confirmatory held-out evaluation in which these 13 antibodies were scored once, after checkpoint selection on a disjoint 12-antibody inner-validation group carved from the 109 training antibodies (Supporting Information Section S9); the surface-shell advantage over the full-grid control persists there for both absolute-field (Δr = +0.065 ± 0.007 over three seeds) and conformer-specific (Δr = +0.062 ± 0.007) prediction, favoring shell + support on all 13 antibodies in every seed.

### 2.5. Network representation and outputs

The network retains DeepGIST’s local three-dimensional U-Net formulation.^26^ Protein structures were represented by five smooth element-specific channels for H, C, N, O, and S; water and ligand atoms were excluded from the inputs. A 48³-voxel input window supplied the local atomic environment, and predictions were evaluated on its central 16³ crop. The model produced three output channels: ΔG_model_, ΔE_model_, and TΔS_tot_. The surface-shell contribution acts on training-window selection and voxelwise supervision, not by adding an ensemble input or replacing the local atomic representation. Each supervised output voxel retains the surrounding atomic context of the 48³ input window. Inference remains a mapping from one structure to its three predicted fields; the network is not given other conformers or a conformer-average reference field.

### 2.6. Surface-shell supervision: geometry, label support, and window selection

Surface-shell supervision uses an explicit molecular geometry to specify the region in which hydration-field errors contribute to training. A NanoShaper molecular surface was computed for each conformer, and a signed-distance field d(r) was generated.^37^ Molecular surfaces were built with NanoShaper 0.7.8 (skin surface, skin parameter 0.45; probe radius 1.4 Å; Bondi (1964) heavy-atom van der Waals radii, hydrogens excluded; grid scale 1.0, perfil 80%).^38^ A trilinear signed-distance field (trimesh) was evaluated on the GIST reference grid (0.5 Å spacing), positive inside the solute; the surface shell A(r) comprises voxels 1–10 Å outside the solute surface. The geometric shell was defined as:

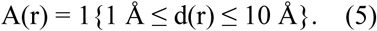

A separate support mask B(r), derived from the reference GIST outputs, identified voxels meeting the sampling-support criterion: mask B(r) marks reference-supported voxels: those with a non-zero, finite GIST estimate in the scored channel (the SDF≥1 Å scored region), distinct from the separate offline window-pool filter (min_sampled_fraction = 0.01, ≥64 active voxels). The reported model used the intersection A∩B. The geometric shell A is defined independently of the thermodynamic target values and can be obtained from structure alone during deployment. In contrast, B requires reference simulation data and is used for training and reference-based evaluation; it is not available from an unsimulated input structure. Geometry and sampling support are therefore distinct components of the formulation. The 1–10 Å interval was retained as the primary definition; 1–5 Å analyses are reported separately rather than substituted after evaluation.

For binary supervision masks, the channel-wise loss is

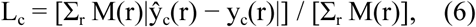

where M is the supervised region and the sums run over the central crop. Equation 6 applies no bulk-tolerance threshold; the DeepGIST-style deadband that suppresses per-voxel residuals below ε is not used here. The three channels were combined using learned scalar Laplace scales,^39^ following uncertainty-based multi-task weighting

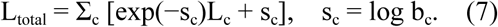

A geometric window-pool filter retained windows whose central crop overlapped the shell and contained at least 1% sampled voxels. The filtered pool contained 427,032 windows per epoch, compared with 2,287,077 in the full-grid pool, a 5.36-fold reduction. This gives the surface-shell formulation two coordinated operations: geometric selection of candidate windows and spatial restriction of the loss within retained crops. The retained-window rule also uses reference sampling support. The present experiments evaluate this combined training formulation and do not isolate the offline window filter from the per-voxel geometric mask.

### 2.7. Ablations and training reproducibility

Four locally trained arms crossed geometric restriction with sampling-support restriction: every voxel, every voxel + support, shell, and shell + support. The last was the reported model. The comparison used matched epoch-based training plans rather than equal optimizer-step counts because window-pool sizes differed. The run records list 364,350 optimizer steps for the every-voxel arm and 72,410 for shell + support. The every-voxel arm used bfloat16 after an earlier fp16 implementation exhibited numerical overflow; the remaining factorial arms used fp16. An eight-epoch run in the shell + support arm differed from the nominal ten-epoch budget and is disclosed in the run manifest.

Published pretrained DeepGIST weights were evaluated zero-shot and fine-tuned on our data as separate adaptation controls, and we additionally tested retraining DeepGIST’s ε-thresholded objective on our labels (Supporting Information Section S2). Because the correspondence between DeepGIST’s target convention and ours is corroborated at the bulk-mean level but not canonically verified per voxel—and because DeepGIST’s 3σ bulk-noise threshold does not transfer to our 100 ns antibody labels (Section S2)—these arms are reported as qualified controls rather than like-for-like benchmarks and are not used to estimate the geometric-supervision effect. Single-target models assessed joint prediction, and an additional experiment used a conformer-difference loss whose weight was set from training-batch loss ratios rather than held-out performance.

Three training seeds were used for the principal factorial comparisons. Differences were paired by seed, and their standard deviations were computed directly from the seed-wise differences. The analysis used |mean difference| ≥ 2 × SD of the paired difference as a descriptive reproducibility threshold. This is not a confidence interval, a conventional hypothesis test, or evidence of equivalence for contrasts below the threshold. Protein-level consistency and seed-level variation are reported separately.

### 2.8. Tests of supervision placement and regional gradient structure

To evaluate whether the surface-shell benefit depended on supervised location rather than volume alone, a displaced-band control moved supervision beyond 10 Å from the molecular surface while matching the shell’s voxel count separately for each conformer. Rank selection gave bands with a median outer boundary of 16.30 Å and a range of 16.03–16.82 Å. Eligible band voxels were at least 16 voxels, or 8 Å, from each grid face. The volume matching was per conformer, not a common fixed count for the entire collection. Two displaced-band seeds were evaluated on both the displaced region and the true shell; the corresponding every-voxel and shell + support regional comparisons used one checkpoint each.

A prespecified band-performance threshold of |r| = 0.15 was not reached by any evaluated arm and was therefore uninformative for assessing whether the band-trained models had learned useful signals. Comparisons with the shell-trained model on the band are reported descriptively; the additional every-voxel versus shell-trained comparison was selected after examining the results. No empirical score is treated as a demonstrated ceiling on achievable band prediction.

For the gradient diagnostic, one checkpoint from each of the every-voxel, shell, and shell + support arms was evaluated under full-grid, shell, and shell-plus-support objectives on identical batches. The primary unfiltered pool comprised 232 batches of 16 windows from 29 training antibodies. The central crop was partitioned into interior, contact, inner shell, outer shell, distal solvent, and geometric padding. Regional gradient vectors were accumulated across batches before squared norms were compared. These accumulated vectors are not the actual sequence of optimizer updates, and their squared norms do not add to the squared norm of the total gradient when cross terms are present.

### 2.9. Conformer-specific evaluation by aligned mean-field removal

A separate evaluation was used to quantify conformer-specific hydration prediction beyond absolute-field agreement. Reference and predicted fields were registered to a common coordinate frame before within-antibody comparison. Conformers were aligned by Kabsch superposition on corresponding Cα atoms (median Cα RMSD 16.4 Å before → 1.43 Å after).^40^ Fields were resampled onto the reference conformer’s grid (origin/spacing as in §2.3) by trilinear interpolation; masks were transformed identically. The scored region is the intersection of the supported shell across the conformers compared; the cross-conformer intersection retains 65.0% ± 4.7% of the combined (union) 1–10 Å shell (and 92% of that intersection is reference-supported). Boundary/missing-support voxels are excluded. The same coordinate transformations were applied to both. For antibody a with Ka eligible conformers, the centered benchmark removes the conformer-average reference field and the conformer-average predicted field separately:

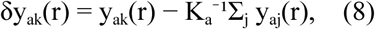

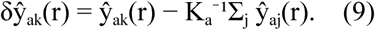

Correlation between these residual fields assesses prediction of within-antibody variation after removing the mean spatial field. The primary benchmark used CpHMD-derived conformers from the corrected mask collection and the supported-shell intersection over 1–10 Å. It did not use a combined CpHMD/GaMD mean. Results for the 1–5 Å shell and reference-conformer exclusion are reported as sensitivity analyses.

A predictor returning the same aligned field for every conformer has zero centered prediction and hence an undefined Pearson correlation because its predicted variance is zero. The centered correlation measures spatial pattern agreement and, by itself, does not establish calibration of residual amplitudes or distinguish all geometric contributions to the changing hydration field.

### 2.10. Additional protein benchmark

The 69 protein entries in the original DeepGIST collection were considered for a protocol-matched reference calculation.^26^ Two entries, 5a6k and 3v51, were excluded because they exceeded the 96 Å grid.

The remaining 67 were prepared as single-chain structures with hydrogens removed, then simulated and analyzed under this work’s reference protocol.

The every-voxel and shell + support arms were evaluated on the same supported 1–10 Å shell. Because each protein contributed one structure, this experiment assesses absolute-field transfer, not within-protein conformer response. Surface and reference-field comparisons were used descriptively to examine the spatial localization of hydration signals across collections.

### 2.11. Metrics, sensitivity analyses, and computation times

Absolute-field performance was measured using Pearson correlation, R², and normalized mean absolute error (nMAE), defined as model MAE divided by the MAE of a constant-bulk predictor on the same evaluated voxels. Metrics were computed within conformers, averaged within antibodies, and then averaged over antibodies. Results are reported separately for the geometric shell A and supported shell A∩B. The reported “±” values describe standard deviations across three training seeds; across-antibody dispersion is reported separately. Neither voxels nor all conformer pairs were treated as independent replicates.

Sensitivity analyses compared alternative mask coverage, selected versus final-epoch checkpoints, reference-conformer exclusion, and shell definitions. For the centered conformer-response benchmark we additionally report, per conformer, the OLS calibration slope (reference residual on predicted residual, free intercept), its intercept, and the predicted/reference residual-variance ratio q. Inference timing used 192³ grids, 2,197 windows per conformer, at least 10 warm-up iterations, and at least 30 timed repetitions on A100 and L40S GPUs. Reference-stage timings were taken from production-run Amber and cpptraj timers. Stage timings are distinguished from a complete workflow, which may also include structure preparation, voxelization, surface construction, data transfer, and conformer generation.

## 3. Results

### 3.1. A conformer-resolved reference collection captures antibody hydration diversity

The sampling design generated ten conformers for each of 126 antibody Fv sequences, providing 1,260 structures before reference-processing and surface-mask exclusions. This matched-reference design enables us to characterize hydration signals relative to the molecular surface and evaluate subtle thermodynamic variations across a single antibody ensemble.

Using pembrolizumab as an example, the structural diversity within a single antibody becomes clear. While framework-aligned conformers share a common Fv architecture, they exhibit distinct rearrangements at CDR loops and framework-adjacent positions (Figure 2A,B). The pairwise CDR RMSD matrix captures these deviations across both sampling methods (Figure 2C). Local hydration renderings and residue-level summaries highlight the thermodynamic impact of these structural differences, showing substantial hydration variation in the L3 and H3 loops as well as several framework segments (Figure 2D–F). Crucially, these shifts reflect genuine variations in the computed GIST fields—our ground-truth reference targets—across discrete structural conformers.

**Figure 2.**
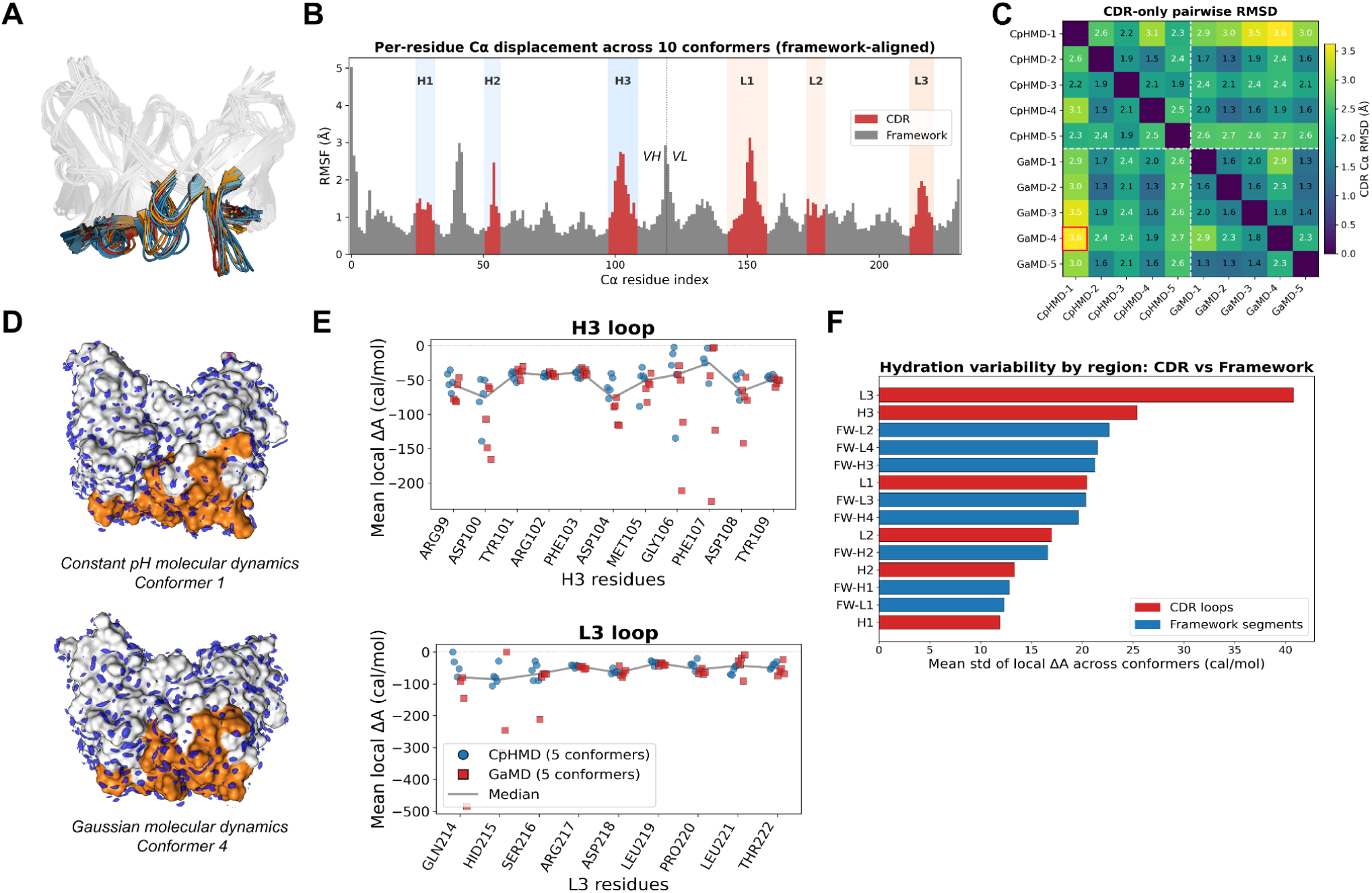
Within-antibody structural and hydration diversity illustrated by pembrolizumab-5GGS. (A) Superposition of the sampled conformers, with loop differences highlighted. (B) Across-conformer Cα structural spread after framework alignment; CDR positions are highlighted and framework positions shown in gray. The plotted ten structures are selected conformers, not a continuous trajectory. (C) Pairwise CDR Cα RMSD for the five CpHMD and five GaMD structures. (D) Hydration renderings for the displayed CpHMD-1 and GaMD-4 examples. (E) Per-residue structure–hydration coupling — per-residue local ΔA (unweighted mean of the per-voxel ΔA label over voxels within the 1–5 Å surface shell of each residue; overlapping neighborhoods assigned to the nearest residue) versus Cα RMSF across the 10 conformers; points colored by CDR (red) vs framework (blue); the local-ΔA–vs–RMSF coupling has Spearman ρ = +0.58. (F) Per-residue hydration across the 10 conformers for pembrolizumab’s L3 and H3 loops (CpHMD vs GaMD conformers shown separately).

### 3.2. Hydration-field localization motivates a geometry shell training strategy

Supervision across the GIST grid is defined by two fundamentally distinct physical constraints: sampling limitations at the solute interface and thermodynamic convergence at the solvent periphery. At the inner boundary (0–1 Å), steric exclusion by solute core atoms restricts solvent occupancy to 22%, yielding sparsely sampled voxels where thermodynamic estimates are less reliable; establishing a 1 Å cutoff prevents the convolutional network from fitting to these physical sampling limitations. Conversely, the outer boundary is dictated by thermodynamic convergence rather than physical accessibility. Because solute-induced structural and energetic perturbations decay rapidly (Figure 3B), voxels beyond 10 Å represent isotropic, bulk water. Supervising this bulk solvent yields negligible gradient signal and wastes representational capacity. Geometrically restricting loss evaluation to the 1–10 Å shell circumvents both limitations, concentrating model capacity on the heterogeneous hydration fields where 50.2% ± 2.3% of the total thermodynamic signal resides, achieving ∼96% reference sampling-support coverage within only 12.34% ± 0.27% of the total grid volume.

**Figure 3.**
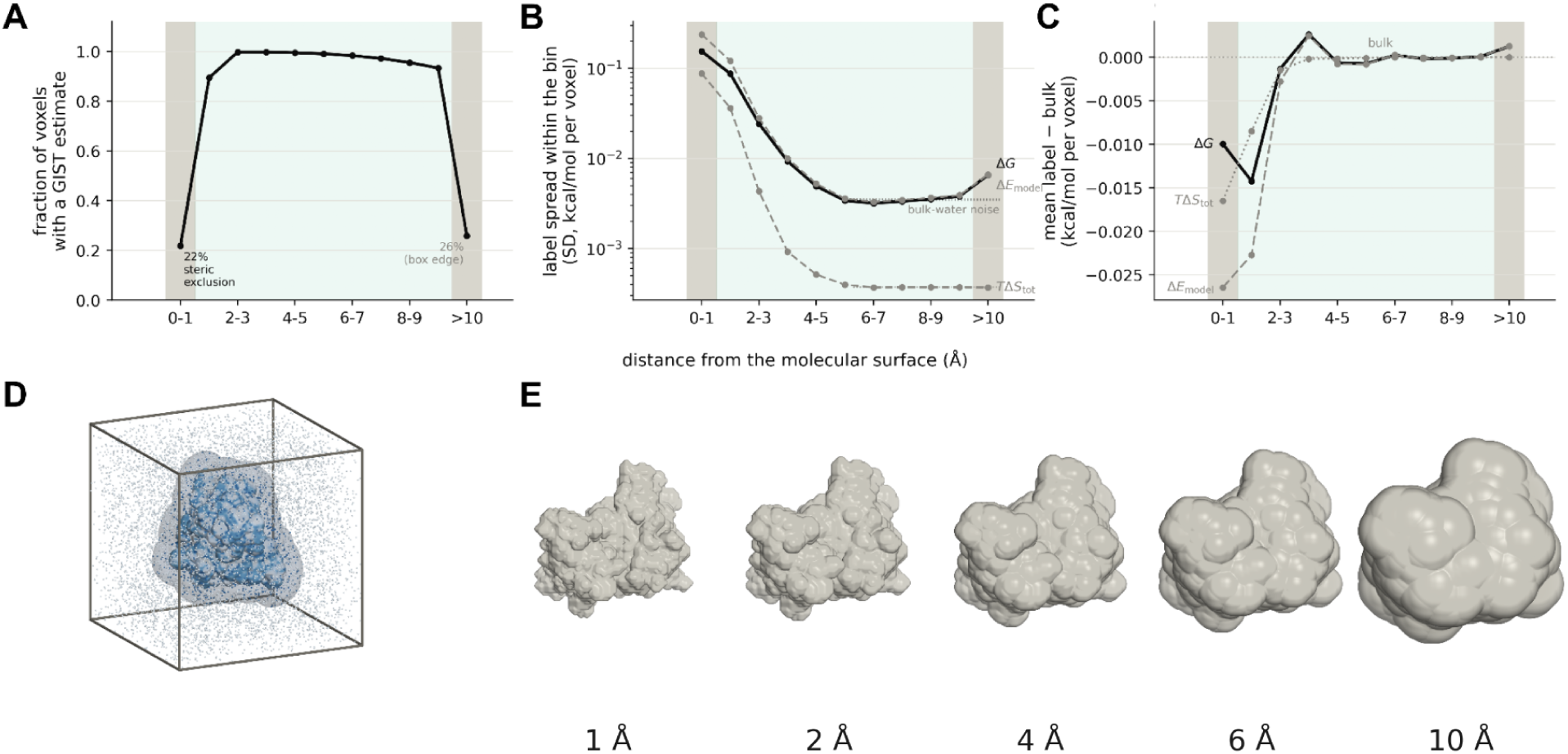
Hydration signal concentration and sampling coverage as a function of distance from the solute surface. Distances are measured from the NanoShaper molecular surface in 1 Å bins (green: supervised 1–10 Å shell; gray: excluded regions). Panels A–C aggregate data across 124 conformers (13 evaluation antibodies). (A) Fraction of voxels per bin that are reference-supported (non-zero, finite reference values). Steric exclusion by the solute limits the 0–1 Å contact layer to 22% occupancy (∼19,300 of 88,150 voxels); reduced occupancy at >10 Å (26%) reflects geometric intersection with simulation box padding. (B) Within-bin standard deviation of free-energy, energetic, and entropic targets (log scale), decaying to the bulk-water baseline (dotted lines) by ∼6 Å. (C) Mean reference value relative to bulk (dotted line: zero departure from bulk). (D) Spatial distribution of thermodynamic signal: the 1–10 Å shell constitutes 12.34% ± 0.27% of the total box volume (12-antibody subset) but captures 50.2% ± 2.3% of the total thermodynamic signal (summed absolute departure from bulk). (E) Three-dimensional renderings of the molecular-surface shell envelope at 1, 2, 4, 6, and 10 Å outward from the solute surface.

This spatial signal concentration reflects general protein solvation physics and is not specific to antibody Fv domains. Across the 67-protein monomer benchmark, voxelwise variance exhibits a similar exponential decay between the contact layer and its asymptotic minimum near 6–7 Å, validating the surface-shell masking strategy across diverse protein topologies. While primary supervision encompasses the complete 1–10 Å shell to preserve spatial field continuity, model performance is also evaluated on the narrower 1–5 Å inner shell where localized thermodynamic perturbations are strongest. This stratified evaluation decouples high-resolution interfacial accuracy from the broader spatial gradients that can otherwise dominate correlation metrics across near-bulk voxels.

### 3.3. Surface-shell supervision improves hydration-field prediction

We evaluated the surface-shell training strategy on absolute hydration fields across the 13-antibody evaluation partition using a unified model that simultaneously predicts all three thermodynamic targets (Table 1).

**Table 1.** Absolute-field prediction on the antibody evaluation partition. Values are mean ± standard deviation across three training seeds, hierarchically averaged over 124 conformers and 13 antibodies. A is the structure-defined 1–10 Å shell; A∩B additionally uses reference-derived sampling support.

| **Target** | **Region** | **nMAE** | **Pearson r** | **R<sup>2</sup>** |
|---|---|---|---|---|
| ΔG<sub>model</sub> | A | 0.5238 ± 0.0053 | 0.8629 ± 0.0053 | 0.7346 ± 0.0119 |
| ΔG<sub>model</sub> | A∩B | 0.4990 ± 0.0060 | 0.8795 ± 0.0054 | 0.7632 ± 0.0126 |
| ΔE<sub>model</sub> | A | 0.5199 ± 0.0052 | 0.8654 ± 0.0061 | 0.7434 ± 0.0149 |
| ΔE<sub>model</sub> | A∩B | 0.4974 ± 0.0060 | 0.8743 ± 0.0063 | 0.7587 ± 0.0157 |
| TΔS<sub>tot</sub> | A | 0.6589 ± 0.0162 | 0.8361 ± 0.0110 | 0.6528 ± 0.0173 |
| TΔS<sub>tot</sub> | A∩B | 0.6547 ± 0.0146 | 0.8372 ± 0.0117 | 0.6550 ± 0.0189 |

We evaluated performance across two spatial definitions: the purely geometric shell (*A*), defined strictly as the 1–10 Å envelope around the solute structure, and the reference-supported shell (*A* ∩ *B*), which additionally restricts evaluation to voxels where the reference GIST simulation converged (*B*).

Within the supported shell (*A* ∩ *B*), the model achieved high correlation for free energy (Δ*G_model_*) and internal energy (Δ*E_model_*), with moderate accuracy for entropy (*T*Δ*S_tot_*). Crucially, performance remained robust (*r* = 0. 863 ± 0. 005 for Δ*G_model_*) when evaluated strictly on the unfiltered geometric shell (*A*). This demonstrates that the model can be deployed directly onto novel, unsimulated structures, bypassing the expensive trajectory sampling and reference calculations entirely.

Factorial ablations indicate that this gain is associated primarily with geometric localization (not isolated from the coupled reference-supported window pool) (Supporting Information Section S4 and Table S2).

To determine how supervisory boundaries influence distance-resolved accuracy, we benchmarked our surface-shell model against a full-grid MAE control — the identical U-Net and target conventions trained on the whole box with the Equation 6 masked loss and no bulk-tolerance threshold (Table 2). Within the structured near-surface contact layer (2–3 Å), where solute-induced thermodynamic perturbations are concentrated, surface-shell supervision markedly improved predictive accuracy, reaching r=0.900 and nMAE=0.363 compared to r=0.814 (nMAE=0.494) for the full-grid MAE control. Conversely, in distal solvent (>10 Å) where the physical environment is an unperturbed bulk continuum, the surface-shell model naturally relaxes toward the uniform bulk baseline (nMAE=0.990, r=0.014). In contrast, full-grid training expends model capacity fitting random thermal sampling noise in the solvent far field. This produces a spurious correlation (r=0.149) and substantial normalized error degradation (nMAE=4.532) relative to the trivial bulk baseline. These comparisons confirm that supervising invariant bulk voxels actively degrades interfacial resolution while providing no genuine predictive utility in bulk solvent.

**Table 2.** Distance-Resolved Free-Energy (ΔG) Accuracy across Supervisory Strategies. Evaluated on GIST-supported voxels (*B*) across the 13-antibody evaluation partition, averaged over three training seeds. Normalized MAE (nMAE) is scaled such that 1.0 corresponds to the error of a constant bulk predictor (< 1.0 indicates predictive skill, > 1.0 indicates worse than bulk). The supervisory arms compare: (i) our surface-shell model trained on the 1–10 Å envelope; (ii) “Local Full-Grid MAE Control,” an internally controlled whole-box baseline trained with the Equation 6 masked L1 loss and no bulk-tolerance threshold (ε = −1) within our identical codebase and target conventions; and (iii) “Published DeepGIST,” the published model weights fine-tuned on our dataset, reported as a qualified adaptation control (detailed in Supporting Information Section S2).

| **Distance Bin** | **Metric** | **Surface-Shell (This Paper)** | **Local Full-Grid MAE Control** | **Published DeepGIST** |
|---|---|---|---|---|
| 2–3 Å (Interfacial) | Pearson *r* | 0.900 | 0.814 | 0.783 |
|  | nMAE | 0.363 | 0.494 | 0.537 |
| 5–6 Å | Pearson *r* | 0.452 | 0.361 | 0.270 |
| 9–10 Å (Shell Edge) | Pearson *r* | 0.042 | 0.064 | 0.025 |
| >10 Å (Distal Bulk) | Pearson *r* | 0.014 | 0.149 | 0.068 |
|  | nMAE | 0.990 | 4.532 | 1.054 |

DeepGIST suppresses bulk-water noise using an ε-thresholded L1 loss that zeroes per-voxel residuals below a bulk 3σ tolerance (ε = 0.00425 kcal/mol for ΔG). This prescription does not transfer to our 100 ns antibody labels (Supporting Information Section S2): our measured bulk 3σ (0.0218 kcal/mol at >15 Å) is unconverged and 2.5–4.1× larger than the typical shell signal (0.00785 kcal/mol), zeroing out the field, while borrowing DeepGIST’s published constant leaves the joint objective seed-unstable (*r* = 0.42 ± 0.23). Because conformer-driven hydration shifts are ∼3.9× smaller than the absolute field (Section 3.4), any global deadband wide enough to silence bulk noise risks clipping the subtle interfacial differences we aim to resolve. Geometric surface-shell masking avoids this trade-off by excluding bulk solvent by location rather than magnitude.

Distance-stratified evaluation confirms that model accuracy maps directly onto physical hydration structure across all three thermodynamic channels (Figure 4A,B). Correlation peaks in the immediate interfacial shells (2–4 Å) before decaying toward baseline noise as the solvent approaches bulk isotropic behavior beyond 6 Å. Binned parity curves comparing mean predicted values against GIST reference bins indicate that while spatial hydration distributions and relative site rankings are preserved, extreme thermodynamic magnitudes exhibit moderate regression to the mean (Figure 4C). Specifically, the model systematically under-predicts the magnitude of the deepest favorable interfacial free-energy wells (shifting predictions slightly toward less negative values near − 1. 0 to − 0. 3*kcal*/*mol per voxel*), alongside increased voxel-level scatter in strongly perturbed regions (Figure 4D), while distal entropic predictions exhibit negligible skill relative to a constant bulk predictor past 6 Å (Figure 4B,C). Consequently, while surface-shell supervision reliably maps and ranks localized hydration sites for relative comparisons, applying strict quantitative cutoffs to extreme predicted values benefits from empirical rescaling against reference GIST distributions or targeted reference GIST simulations on prioritized structures to recover unattenuated voxel magnitudes.

**Figure 4.**
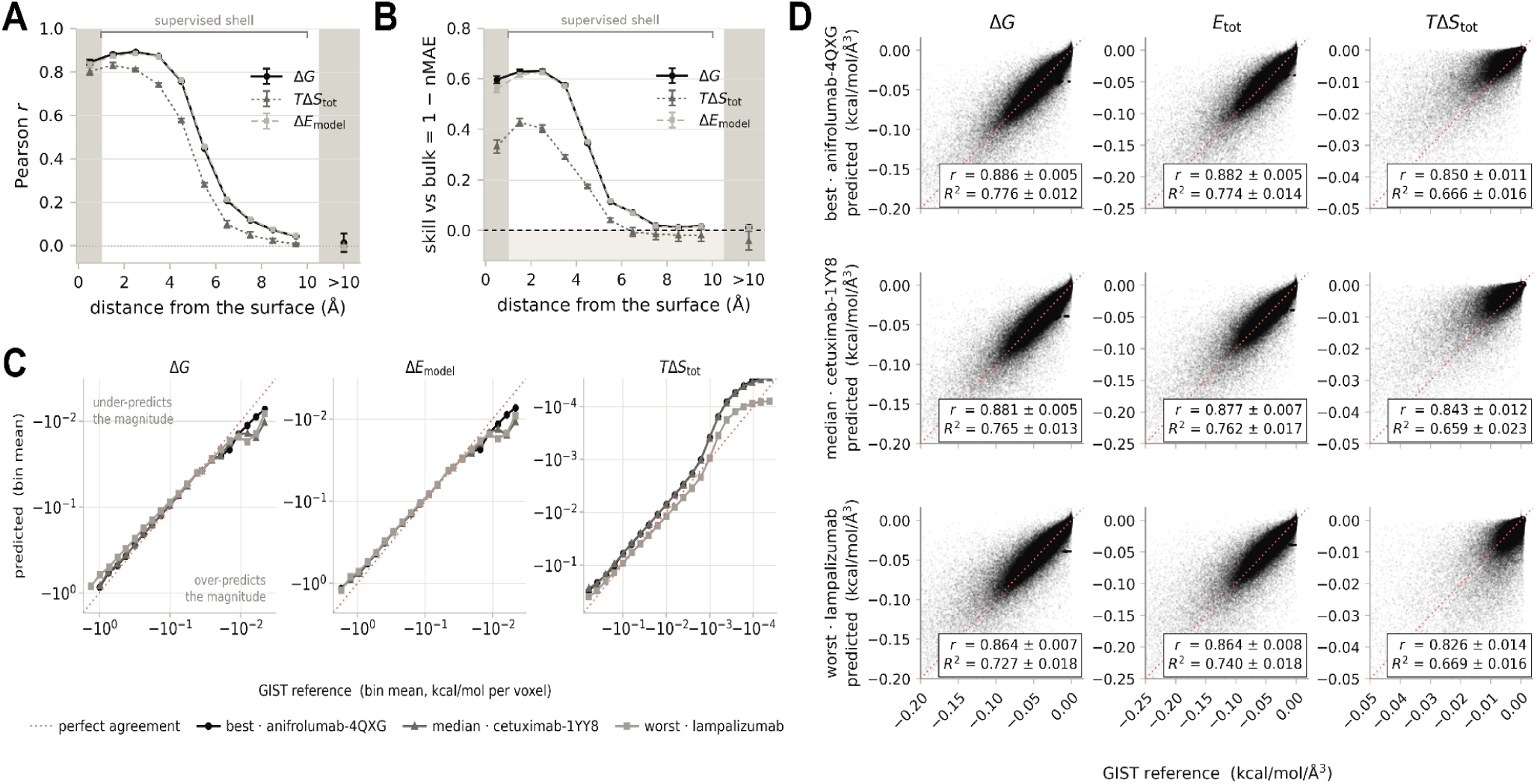
Absolute-field prediction, distance-resolved skill, and calibration of the surface-supervised model. (A) Pearson correlation (r) and (B) skill relative to a constant bulk predictor (1-nMAE) as a function of distance from the solute surface across free-energy, energetic, and entropic targets (bracket marks the supervised 1–10 Å shell). (C) Reference-binned calibration curves comparing predicted versus reference values against the identity line (dashed). (D) Representative predicted versus reference distributions across best-, median-, and worst-performing evaluation antibodies (anifrolumab-4QXG, cetuximab-1YY8, and lampalizumab). **Values are per-voxel integrated (voxel volume 0.125 Å³).** Displayed uncertainties reflect training-seed standard deviations.

### 3.4. Surface-shell supervision accurately predicts hydration differences across antibody conformers

While absolute-field metrics establish the general utility of surface-shell supervision, they do not show that the model correctly predicts thermodynamic differences between distinct structural states of the same antibody (i.e. conformations). Across the CpHMD evaluation set, the raw absolute hydration field has a root-mean-square (RMS) amplitude ∼3.9 times larger than the conformer-specific variations. Because the static, fold-dependent background dominates the raw thermodynamic field—exhibiting an amplitude nearly four times larger than within-antibody conformational variations—a model could achieve deceptively high absolute accuracy merely by memorizing an invariant spatial template. To eliminate this artificial boost and isolate genuine conformational sensitivity, we implemented a baseline-subtracted evaluation benchmark. We subtracted each antibody’s mean aligned field from both the reference simulations and model predictions (Equations 8–9), and evaluated the residual fields strictly within the registered, supported 1–10 Å shell across 13 held-out evaluation antibodies (Figure 5A).

**Figure 5.**
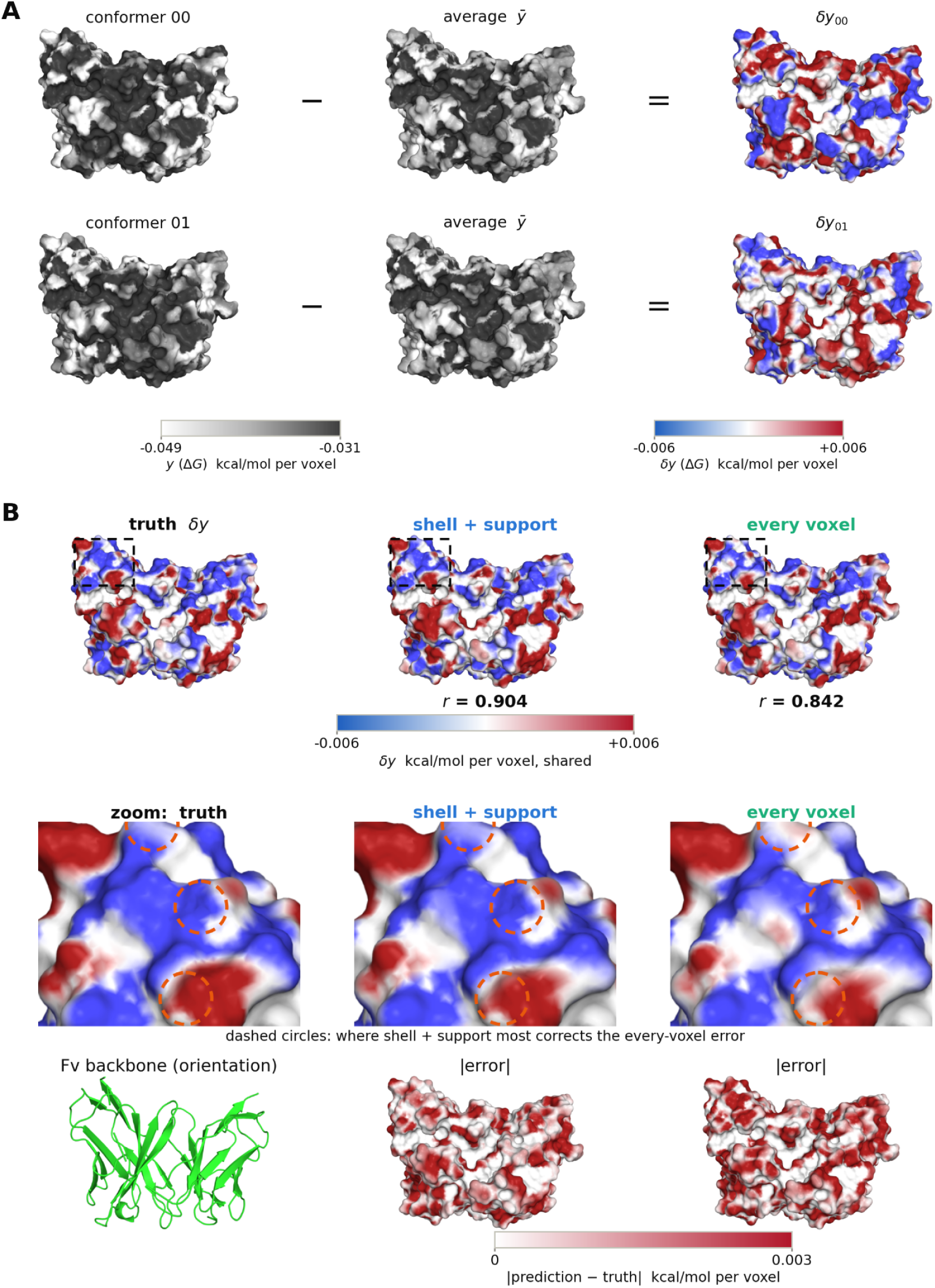
Surface-shell supervision resolves subtle conformer-specific hydration shifts. (A) Conceptual workflow of baseline subtraction illustrated for two representative conformers. Subtracting the antibody’s conformer-average field (y) from each individual conformer field (y) isolates the localized, state-specific residual thermodynamic variations (y). Centering uses all eligible conformers for that antibody. (B) Molecular-surface renderings comparing ground-truth GIST residuals against predictions from the unconstrained every-voxel control (r=0.842) and the surface-shell model (r=0.904), plotted on a shared signed color scale (-0.006 to +0.006 kcal/mol per voxel); the displayed antibody is ustekinumab-3HMW, whose shell+support centered response is the median of the 13. Restricting supervision to the surface shell sharpens localized interfacial hydration boundaries. Quantitative benchmark metrics, seed standard deviations, and seed-paired contrasts across all 13 evaluation antibodies are reported in Table 3.

**Table 3.** Conformer-specific residual hydration prediction. Evaluation used the CpHMD-derived conformers of 13 antibodies in the corrected mask collection, after separate mean-field subtraction of reference and predicted fields. The scored region was the supported 1–10 Å shell intersection. Registration and aggregation are described in Section 2.9. Across the 13 antibodies every antibody favored shell + support (13/13); the per-antibody ΔG effect was +0.0665 ± 0.0022 (between-antibody SD, A∩B Pearson r), distinct from the three-seed SD of the contrast (±0.0097).

| **Supervision** | **Residual Pearson r** | **Seed-Paired Contrast** | **Centered Pearson r** |
|---|---|---|---|
| Every voxel | 0.8451 ± 0.0049 | Every voxel → Shell | + 0.0584 ± 0.0009 |
| Shell | 0.9035 ± 0.0052 | Every voxel → Shell + support | + 0.0607 ± 0.0048 |
| Shell + support | 0.9058 ± 0.0027 | Shell → Shell + support | + 0.0023 ± 0.0047 |

As detailed in Table 3, the standard every-voxel control already recovered substantial residual structure (r = 0.8451 ± 0.0049), showing that 3D convolutional networks inherently possess baseline conformational sensitivity. Restricting supervision to the geometric shell increased the residual Pearson correlation to 0.9035 ± 0.0052, while the shell + support model reached 0.9058 ± 0.0027. Seed-paired contrasts demonstrated a consistent gain of +0.0607 ± 0.0048 from every-voxel to shell + support supervision, with positive improvements observed across all 13 evaluated antibodies (Table 3). In contrast, the minor gain from adding empirical sampling support to the geometric shell (+0.0023 ± 0.0047) fell within seed-level variability; the geometric mask and the coupled reference-supported window pool together account for the majority of the benefit, and these experiments do not isolate the per-voxel mask from the window pool. Visually, restricting supervision to the geometric surface shell significantly sharpened dynamic residual accuracy over baseline whole-grid training (Figure 5B).

Because Pearson correlation is scale-invariant, spatial agreement alone cannot prove that predicted fluctuations possess the correct thermodynamic magnitude. We therefore evaluated the normalized mean absolute error (nMAE), defined as the residual MAE divided by the mean absolute reference residual, where a “no-change” prediction yields a baseline error of exactly 1.0. The shell + support model achieved an nMAE of 0.4939 ± 0.0053, effectively halving prediction error relative to the no-change baseline and outperforming the every-voxel control (0.5984). Furthermore, the model recovered approximately 81% of the reference residual variance (variance ratio of 0.8098) with an ordinary least-squares regression slope within 0.01 of unity. The residual nMAE (0.494) indicates that the network recovers, rather than compresses or exaggerates, the magnitude of hydration shifts. To probe amplitude we regressed, per conformer, the reference residual on the predicted residual (OLS, free intercept); the mean slope (0.99 ± 0.03) is consistent with calibrated recovery. (This is the reference-on-prediction direction; the prediction-on-reference slope is r·√q ≈ 0.82.) This improvement remained robust during sensitivity analyses on the narrower 1–5 Å shell and upon jackknife reference-conformer exclusion.

Two negative controls confirmed that this predictive performance reflects genuine biophysical state recognition rather than computational artifacts. In a predeclared permutation control where each conformer’s predicted residual was scored against a mismatched reference conformer from the same antibody, the shell + support correlation collapsed from 0.9058 to -0.2246, closely matching the -0.25 mathematical expectation for centering five exchangeable states (Section S6), while normalized error surged to ∼1.42. A distance-only comparator recovered only r = 0.130 (nMAE 0.992; ∼2% of residual variance), far below the model, indicating that the conformer-specific signal is a learned chemical response rather than a moving radial profile. Notably, these gains emerged directly from standard surface-shell supervision without requiring auxiliary contrastive or pairwise difference loss terms during training (Section S7).

### 3.5. Absolute-field transfer to an additional protein reference set

To assess whether the surface-aware training advantage persisted outside the antibody domain, we evaluated the antibody-trained models—without any additional fine-tuning—on 67 diverse monomeric structures from the original DeepGIST collection (with reference fields regenerated under this work’s strict protocol).

On the supported 1–10 Å shell, the shell + support model achieved a Pearson correlation of 0.8634 ± 0.0069, outperforming the every-voxel control (0.7917 ± 0.0144) on all 67 structures, with corresponding improvements in R² and nMAE (Table 4). Remarkably, all 67 individual structures favored the shell + support model across all three performance metrics. While this single-structure-per-protein dataset specifically evaluates absolute-field transfer rather than conformer-specific dynamics, this robust zero-shot generalization confirms that the learned surface-shell mapping captures fundamental solvation physics rather than simply overfitting to the conserved antibody fold. (Supplementary provenance, original-partition summaries, and paired contrasts are provided in Supporting Information Section S8).

**Table 4.** Absolute-field transfer to 67 additional structures, including the single-chain Fv fragment 1mfa. Both models were trained only on the antibody collection. Values are mean ± SD across three training seeds, with protein-level aggregation on the same supported 1–10 Å shell. One structure per protein permits absolute-field evaluation, not the centered benchmark in Table 3.

| **Arm** | **Pearson r** | **R<sup>2</sup>** | **nMAE** |
|---|---|---|---|
| Every voxel | 0.7917 ± 0.0144 | 0.6101 ± 0.0214 | 0.6077 ± 0.0080 |
| Shell + support | 0.8634 ± 0.0069 | 0.7265 ± 0.0175 | 0.5075 ± 0.0069 |

### 3.6. Inference supports repeated hydration mapping without reference-label generation

By completely bypassing both the restrained-water trajectory generation and the rigorous reference GIST calculation, predicting these fields via our deep-learning architecture is approximately 4,600 to 4,971 times faster than the traditional CPU GIST analysis stage alone, enabling rapid thermodynamic mapping across vast conformational ensembles (Supporting Information Section S13).

## 4. Discussion

A useful hydration surrogate must capture both the heterogeneous environment around a protein and the changes that occur upon conformational shifts. Surface-shell supervision focuses the prediction to areas where accuracy is paramount, while the matched-conformer benchmark determines if the resulting predictions preserve structural differences. Together, they shift the focus from reproducing absolute maps to evaluating structure-dependent solvent descriptions.

### 4.1. Molecular geometry as a prior on where hydration should be learned

The physical rationale for surface-directed supervision is grounded in nanoscale hydrophobicity studies demonstrating that water responds to the topographical and chemical arrangement of groups, not just bulk surface composition. Our approach uses surface geometry to select training windows while retaining a three-dimensional volumetric solvent field, distinguishing it from vertex-confined surface representations like MaSIF.^41,42^ Furthermore, unlike DeepGIST,^26^ which accounts for finite sampling via bulk-solvent error tolerances that do not transfer cleanly to our 100 ns antibody labels (Section 3.3 and Supporting Information Section S2), our geometric criterion defines a near-surface domain entirely independent of target magnitudes. Because distance-resolved performance is strongest in the inner layers, this aligns network supervision directly with the most relevant molecular observable.

### 4.2. Quantifying a hydration response rather than displaying multiple maps

While rapid structure-based hydration prediction predates this study,^23,24,43^ our primary contribution is a matched-reference test that rigorously evaluates whether the surrogate reproduces conformer-specific deviations. The enabling methodological contribution is geometry-defined surface-shell supervision; the central scientific result is the demonstrated improvement in conformer-specific hydration prediction. Mean-field removal separates this conformer-specific response from absolute-field agreement, ensuring that a conformer-invariant spatial template cannot artificially inflate accuracy.

Magnitude-sensitive and pairing controls substantiate this capability: the surface-directed model achieved a normalized centered MAE of 0.494, outperforming every-voxel supervision (0.598) and a zero-change baseline. Mismatching predictions and references among conformers of the same antibody worsens the error beyond the zero-change baseline, confirming that the benchmark is sensitive to correct structural pairing. Additionally, a distance-only comparator failed to reproduce this response, clarifying that surface geometry specifies where the model learns, while the surrounding atomic configuration determines what it predicts.

### 4.3. Scope, limitations, and practical applications

Antibody interaction environments vary across structural states^44,45^ and hydrophobicity inferred from GIST is highly dependent on conformational and protonation-state sampling.^29^ Our framework successfully approximates these structure-dependent conditional solvent fields without repeating reference calculations for every conformer.

However, these fields are conditional building blocks, not complete ensemble free energies.^46,47^ They do not introduce thermodynamic population weights or account for solute configurational entropy (a distinct problem explored in approaches like Flexi-GIST^48^). Consequently, linking these rapid conditional maps to specific biophysical properties—such as affinity, viscosity, or aggregation—remains a testable extension requiring matched experimental validation rather than an assumed outcome.^7,49,50^ Finally, while our 67-structure evaluation supports absolute-field transferability under a common reference protocol, future validation on independent matched-conformer datasets will be necessary to fully establish conformer-specific transferability across diverse protein classes.

## 5. Conclusions

Surface-shell supervision and conformer-specific evaluation address complementary requirements for learning protein hydration: concentrating training on highly relevant solvent environments and establishing whether predictions accurately reflect changes among related structures. In our antibody validation collection, the surface-directed formulation improves both absolute-field prediction and the recovery of conformer-specific change. A confirmatory held-out evaluation, in which the 13 assessed antibodies informed neither the weights nor model selection, reproduced the shell + support advantage over the full-grid control for both absolute-field (Δr = +0.065 ± 0.007) and conformer-specific (Δr = +0.062 ± 0.007) prediction across three seeds (Supporting Information Section S9), indicating the central comparison does not depend on checkpoint selection. Magnitude-sensitive and pairing controls indicate that this learned response is not reducible to a shared spatial map or a simple radial profile. Ultimately, this framework enables the rapid comparison of structure-conditioned hydration environments, transforming solvent reorganization into a quantitatively evaluated component of structural analysis and molecular design.

## Data and Software Availability

Training and evaluation code, surface-shell masking scripts, and trained model weights will be made publicly available on GitHub/Zenodo upon publication (repository URL to be added prior to final publication). Molecular dynamics simulations and GIST calculations were performed using AMBER24 and CPPTRAJ (v6.24.0; gigist), and molecular surfaces were generated with NanoShaper (v0.7.8). Starting antibody structures derive from the clinical-stage dataset of Jain et al. (ref 32), and the 67 monomeric protein structures derive from the DeepGIST benchmark (ref 26). Constant-pH MD conformers were supplied by the Waibl group (University of Innsbruck) and remain subject to their original distribution terms. All architectural, masking, and training hyperparameters required to reproduce the method are provided in Section 2 and the Supporting Information.

## Acknowledgments

The authors thank the Waibl group at the University of Innsbruck for providing antibody structural inputs and CpHMD-derived conformers.

## Supplementary Information & Figures

### Section S1. GaMD Simulation Protocols and Production Run Specifications

Gaussian-accelerated MD conformers were generated in this work with AMBER24 (pmemd.cuda), dual-boost GaMD (igamd = 3; iE = 2, threshold energy set to its upper bound (E = Vmin + 1/k)) on both the dihedral and total potential, with σ₀(P) = σ₀(D) = 6.0 kcal/mol. Each system was minimized, heated, and relaxed, followed by 2 ns of conventional MD and an 8 ns GaMD equilibration/update stage (2 ns statistics collection + 6 ns boost update; ntave = 115,000). Production was a single 200 ns NVT trajectory per structure (nstlim = 1×10⁸ steps, dt = 2 fs; 300 K with a Langevin thermostat, γ = 2.0 ps⁻¹; 8 Å nonbonded cutoff; SHAKE on all bonds to hydrogen, ntc = ntf = 2), writing coordinates every 20 ps (10,000 frames). The five conformers per antibody are the top-five PMF-reweighted k-means clusters of the production trajectory. Constant-pH MD conformers are the five k-means representatives of the externally supplied trajectories of Waibl et al.; their constant-pH production settings are given in that reference (the constant-pH input was not regenerated here).

### Section S2. Comparison to DeepGIST, and Why Its Bulk-Noise Tolerance Does Not Transfer to Our Labels

Section 3.3 benchmarks the surface-shell model against an internally controlled full-grid baseline, and Section 2.7 states that a like-for-like comparison to DeepGIST’s own objective and released weights is complicated by differences in target convention and sampling-noise regime. This section gives the full comparison and the measurement behind that statement. The short version is that every DeepGIST variant we can place on our held-out antibodies lands at or below our full-grid control and none reaches the surface-shell model; and that a *faithful* reconstruction of DeepGIST’s bulk-noise tolerance cannot be built on our data—not because our simulations are deficient, but because the quantity that tolerance is derived from is, on antibody-scale labels, larger than the signal it would threshold.

### S2.1. Direct comparison

Pearson *r* for ΔG on the 13 held-out antibodies, supported shell (A∩B), same evaluation pipeline used throughout the paper (mean ± SD over three training seeds unless noted):

| **Model** | **ΔG Pearson r** | **Seeds** |
|---|---|---|
| **Surface-shell model (this work)** | **0.880 ± 0.005** | 3 |
| Full-grid MAE control (ε = −1) | 0.813 ± 0.013 | 3 |
| DeepGIST, published weights, zero-shot | 0.784 | deterministic |
| DeepGIST, published weights, fine-tuned on our data (arm M1ft) | 0.781 ± 0.003 | 3 |

Both published-weight arms sit ∼0.10 below the surface-shell model and just below our own full-grid control. They are reported as *adaptation controls*, not as a like-for-like benchmark: the correspondence between DeepGIST’s target convention and ours is corroborated at the bulk-mean level (Section S2.4) but not canonically verified at the per-voxel label level, so no superiority claim is rested on them.

We also retrained DeepGIST’s *objective* from scratch under our own data and conventions, which removes the convention caveat. A single-target ΔG head trained at DeepGIST’s published tolerance reaches *r* ≈ 0.81 (provisional, fewer than three seeds); a joint three-target head at the same tolerance is seed-unstable (*r* = 0.42 ± 0.23), consistent with the objective operating near the degenerate regime identified in Section S2.3. These retrained-objective arms are reported as provisional, support no conclusion on their own, and are not used in any headline comparison. They are included because the natural question—“what happens if you train DeepGIST’s loss on your own data?”—has an answer, and that answer does not change the ordering above.

### S2.2. The objective is the same function; only the threshold differs

DeepGIST’s training loss is an epsilon-thresholded L1: a per-voxel residual |ŷ − y| contributes to the loss only where it exceeds a threshold ε, and is zeroed below it. Our pipeline uses the identical functional form; the full-grid MAE control differs from a faithful DeepGIST objective in the *value* of ε alone. The control sets ε = −1, which makes the threshold inert and the loss a plain masked mean absolute error (Equation 6). A faithful DeepGIST comparator would instead set ε to DeepGIST’s own prescription—**3σ of the quantity over a bulk region**—which DeepGIST fits on its reference system (a single monomer at 200 ns) to ε = 0.00425 / 0.00446 / 0.00063 kcal/mol for ΔG / ΔE / TΔS. The question Section S2.3 answers is whether that prescription yields a usable threshold when re-executed on our labels.

### S2.3. Re-measuring ε on our own bulk

We re-ran DeepGIST’s 3σ-over-bulk procedure on our own 100 ns antibody labels: 40 training-side conformers, bulk taken as signed distance > 15 Å from the solute surface, restricted to GIST-sampled voxels. The restriction is load-bearing: 78–85% of nominal far-field voxels per conformer are exact zeros—padding outside the GIST calculation region, not water—and averaging them in biases both the mean and the 3σ. Pooled over 38.7 M sampled voxels:

| **Target** | **Our bulk mean** | **DeepGIST mean** | **Our 3σ** | **DeepGIST ε** | **3σ ratio** |
|---|---|---|---|---|---|
| ΔG | −0.0375 | −0.0402 | 0.0218 | 0.00425 | 5.1× |
| ΔE | −0.0375 | −0.0402 | 0.0220 | 0.00446 | 4.9× |
| TΔS | ~0 | ~0 | 0.0011 | 0.00063 | 1.8× |

The bulk mean reproduces DeepGIST’s to within ∼7% (Section S2.4). The bulk 3σ is ∼5× larger for the two energetic targets. Three features of this measurement, any one sufficient, show that the 3σ prescription does not yield a threshold we can adopt:

**(a) There is no converged value.** Sweeping the bulk cutoff moves the ΔG 3σ by a factor of 1.66 with no plateau:

| **Bulk cutoff** | **Sampled voxels** | **ΔG 3σ** | **ΔG mean** |
|---|---|---|---|
| > 10 Å | 61.5 M | 0.0194 | −0.0380 |
| > 15 Å | 38.7 M | 0.0218 | −0.0375 |
| > 20 Å | 19.5 M | 0.0247 | −0.0368 |
| > 25 Å | 7.3 M | 0.0282 | −0.0358 |
| > 30 Å | 1.8 M | 0.0322 | −0.0343 |

“3σ over bulk” only names a number if the number is flat in the cutoff. Here it is not, so the procedure would supply a free parameter dressed as a measurement.

**(b) It moves the wrong way.** The 3σ *rises* monotonically with distance while the bulk mean drifts slightly toward zero (−0.0380 to −0.0343 kcal/mol). Residual solvation structure decays outward, so a genuine bulk-noise estimate should fall and then flatten (as observed in the 6–9 Å interior of the shell in Figure 3B). Because our restrained MD trajectories use a truncated octahedral solvent box with a 10 Å buffer (Section 2.2), distances beyond 15–30 Å sample the imaged box corners and edges, where voxel counts collapse (61.5 M at 10 Å to 1.8 M at 30 Å) and partial-occupancy edge effects inflate variance. The outer cutoffs measure box geometry, not bulk water.

**(c) Every candidate threshold exceeds the signal it would threshold.** The characteristic ΔG field scale on the GIST-supported shell is 0.00785 kcal/mol (distinct from the full within-conformer spatial SD of 0.0281 kcal/mol in Figure S5D, which is weighted by extreme interfacial tails). Each 3σ candidate (0.0194–0.0322 kcal/mol) is 2.5–4.1× that typical field scale. An ε above the field scale does not regularize the objective, it deletes it: nearly every residual falls below threshold and the loss reports ∼0. Even lowering the multiplier to 2σ (0.0145 kcal/mol at >15 Å) still exceeds the typical shell signal, while shrinking ε further allows bulk thermal noise across the far-field volume to leak back into the gradients. By contrast, DeepGIST’s published 0.00425 is ∼54% of our shell field scale—inside the signal—and we confirmed before committing training that it leaves about one voxel in five above threshold, so an arm trained at the published constant does learn. Taken together, a *faithful local-ε* tolerance arm cannot be constructed on our data: the value the procedure returns is unconverged, dominated by box geometry, and larger than the hydration signal. The closest trainable faithful arm therefore borrows DeepGIST’s published constant, which is noise-mismatched to our 100 ns labels and (Section S2.1) seed-unstable. This is why the paper reports an improvement over an internally controlled full-grid MAE control rather than over a bulk-tolerance objective, and makes no claim to improve on DeepGIST’s bulk-noise handling.

### S2.4. The bulk mean agrees—convention and simulation validity

The 5× gap in 3σ is a statement about sampling noise and box-edge geometry, not about data validity, and the same measurement makes that explicit. The bulk **means** agree with DeepGIST’s to 6.9% on ΔG and 6.9% on ΔE, and TΔS is indistinguishable from zero in both (ours 3.9 × 10^−6^, theirs −1 × 10^−5^). These three numbers pin a sign, a magnitude, a unit, and a zero simultaneously: a half- versus full-counting of the solute–water energy would be a factor-of-two discrepancy, a bulk-correction difference would shift the mean by the bulk constant, and a density- versus per-voxel-unit error would shift it by the voxel volume (0.125 Å^3^). None of those is a 7% effect, so the energy convention—the quantity that would flag an invalid simulation—is the quantity that matches.

The 3σ gap itself is accounted for without invoking any defect. DeepGIST’s own data show the bulk 3σ of the water density falling with simulation time (0.270 at 30 ns to 0.107 at 200 ns), so our 100 ns labels are expected to be roughly 1.4× noisier than their 200 ns reference on trajectory-length grounds alone; the remainder of the 5× is attributable to the unstated bulk-region definition, box-edge sampling outside the 10 Å solvent buffer (Section S2.3a–b), and pooling across 40 distinct antibody conformers. We do not attempt to decompose the residual.

Finally, the signal is demonstrably real and reproducible: the surface-shell model reaches *r* = 0.88 on 13 antibodies it never saw during training, stable across three seeds, and recovers conformer-specific hydration responses on those unseen structures. A mis-specified or unconverged field would not generalize in this way—noise does not generalize, structure does.

### S2.5. Interpretation

DeepGIST’s bulk-noise tolerance presumes that the bulk noise floor sits well below the hydration signal, which holds for a small monomer sampled to 200 ns. At antibody Fv scale and 100 ns, the measured bulk 3σ (0.0218 kcal/mol) is comparable to or above the shell field scale (0.00785 kcal/mol), so a *global noise* criterion cannot separate signal from noise—thresholding at the noise floor would discard most of the field. This geometric separation is especially critical for conformer-resolved prediction, where within-antibody hydration variations are ∼3.9× smaller in RMS amplitude than the static absolute field (Section 3.4) and would be disproportionately attenuated by any global residual deadband. The surface-shell construction acts on a different axis: it selects *where* supervision is applied, by solute-surface geometry, rather than *how large a residual* is trusted, by a noise threshold. It is this geometric axis, and not a noise tolerance, that produces the improvement reported in Section 3.3.

### Section S3. Multi-Task Joint Architecture vs. Dedicated Single-Target Networks

On ΔG and ΔE the dedicated single-target models match the joint multi-task model to within seed variability (joint − single Δr = −0.007 and −0.005; neither contrast survives the three-seed noise band). On TΔS the joint model scores higher (Δr = +0.054), but the seed-to-seed SD (0.060) exceeds the effect, so no difference is claimed. The multi-task model therefore shows no resolved performance difference from dedicated single-target models under this comparison while predicting all three channels in a single pass, which is why it is used throughout.

### Section S4. Factorial Ablation of Surface-Shell Supervision and Sampling Support

To dissect the mechanisms underlying the performance gains of surface-shell supervision, we conducted a locally trained factorial ablation decoupling geometric volume restriction from empirical sampling support (Table S2). Models were trained under four distinct supervisory regimes: unconstrained full-grid supervision (“Every voxel”), sampling-restricted full-grid supervision (“Every voxel + support”), unconstrained geometric shell supervision (“Shell”), and sampling-restricted shell supervision (“Shell + support”).

The transition from full-grid supervision to the geometric 1–10 Å shell accounts for essentially all observed performance gains (+0.0657 ± 0.0056 paired Pearson r increase). In contrast, applying sampling support without geometric boundaries provided a marginal, high-variance gain (+0.0265 ± 0.0217) that failed to reliably clear seed-level uncertainty. Furthermore, combining sampling support with the geometric shell yielded no resolved improvement over the purely geometric shell (+0.0008 ± 0.0042).

To verify that these gains reflect interfacial physics rather than a generic artifact of reduced supervisory volume, we trained an equal-volume negative control using a displaced shell located in distal bulk solvent (>10 Å from the solute surface). Models supervised on this displaced band failed to capture near-surface thermodynamic structure (r < 0.15 within the 1–5 Å layer), confirming that representational capacity must be concentrated explicitly on the physically perturbed interfacial domain.

### Section S5. Volume-Matched Displaced-Band Control and Regional Gradient Diagnostics

**Figure S5.**
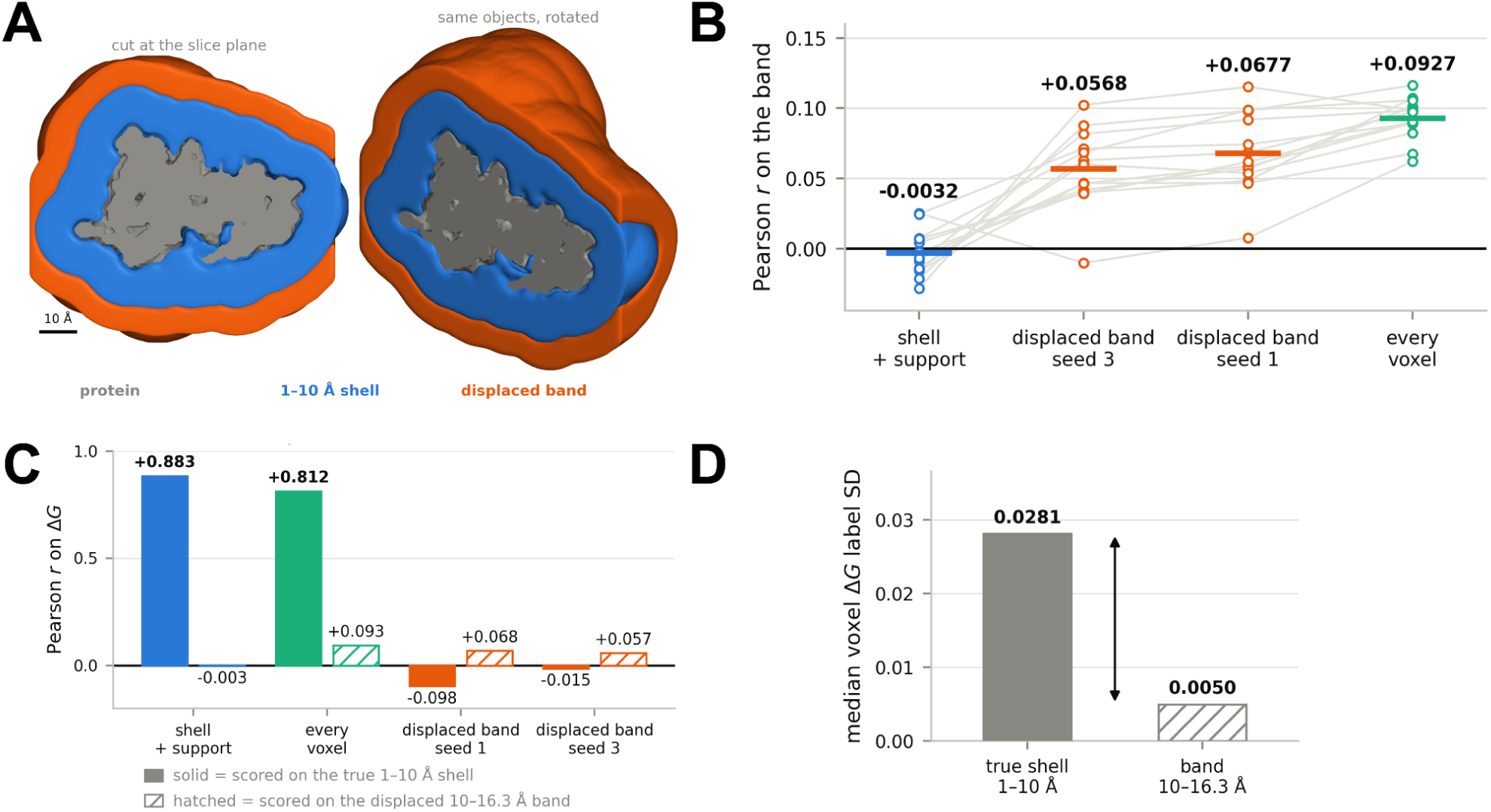
An equal-volume displaced-band control tests the spatial placement of supervision. (A) Two views of the same cutaway geometry: protein in gray, the true 1–10 Å shell in blue, and the displaced band in orange. Matching applies to three-dimensional voxel counts separately for each conformer, not to the area visible in a cutaway. The band starts beyond 10 Å, has a median outer boundary of 16.30 Å, and excludes voxels within 8 Å of a grid face. (B) Antibody-level correlations evaluated on the displaced band, with connected points denoting the same antibody across arms and horizontal marks giving the displayed arm means. (C) Correlations evaluated on the true shell (solid bars) and displaced band (hatched bars). The shell + support and every-voxel values come from one checkpoint each; displaced-band seeds 1 and 3 are shown separately, not averaged as a three-seed experiment. (D) Median within-conformer spatial label standard deviations in the two regions, 0.028124 and 0.004954 before rounding, a 5.68-fold difference over the reported 124 conformers. This spread is not model uncertainty. Equal supervised volume therefore does not equalize label signal. The prespecified band-performance gate was uninformative, and within-run band comparisons are descriptive (Section 2.8 and Supporting Information Section S5).

To confirm that the spatial location of supervision, and not merely the reduction in training volume, drives model performance, we evaluated a volume-matched displaced-band control (Figure S5A). For each conformer, we shifted the supervision mask into distal solvent while strictly matching the exact voxel count of its true geometric shell. We then evaluated both the shell-trained and band-trained models on their respective regions.

The results demonstrate that arbitrarily downsampling the training grid does not reproduce surface-shell accuracy (Table S3; Figure S5C). The two models trained on the displaced band completely failed to predict hydration in the true surface shell, yielding correlations near or below zero (−0.0980 and −0.0151). In contrast, the locally trained shell + support checkpoint maintained high accuracy on the true shell (r = 0.8832). On the displaced band itself, the band-trained models achieved correlations slightly above zero (0.0677 and 0.0568), outperforming the shell-trained model (−0.0032) in that specific far-field region (Figure S5B). This location-dependent behavior confirms that geometric placement targets a unique thermodynamic regime, refuting the hypothesis that any equally sized supervision mask is interchangeable.

This failure of the displaced band is physically explained by the depletion of the thermodynamic signal away from the protein surface. The median within-conformer reference-label standard deviation was 0.0281 in the true shell but only 0.0049 in the displaced band—a 5.68-fold collapse in spatial label spread (Figure S5D). Therefore, geometric supervision works precisely because it restricts the model to the high-variance, signal-rich region, explicitly isolating the molecular geometry from the low signal-to-noise ratio of bulk solvent.

Finally, a regional gradient diagnostic explicitly revealed the numerical mechanism by which full-grid training limits model performance. In an unfiltered window pool, the critical surface shell comprised just 9.4% of central-crop voxels, whereas distal solvent and out-of-grid padding dominated at 66.7% and 20.6%, respectively. When evaluating a standard full-grid objective, the ratio of accumulated squared gradient norms originating from this uninformative distal/padding region overwhelmed the gradients from the surface shell by massive factors—ranging from 6.3 × 10³ to 9.1 × 10⁴ across inspected checkpoints. By explicitly masking out the bulk solvent during training, the surface-shell strategy prevents the network’s optimizer from being swamped by coherent far-field residuals, ensuring that model capacity is dedicated strictly to learning near-surface thermodynamic physics.

### Section S6. Mathematical Derivation of the Centered Permutation Baseline

When evaluating model residuals against mismatched conformer reference fields within the same antibody, the observed correlation collapsed to −0.2246, tracking a theoretical floor of −0.25. This negative correlation is an algebraic consequence of mean-centering exchangeable random variables. For an ensemble of *K* independent conformer states *Y_i* with identical variance, the centered residual is defined as *δY_i* = *Y_i* − *Y_mean*, where *Y_mean* = (1/*K*) Σ *Y_j*. Because the sum of all centered residuals across the ensemble must equal zero by definition (Σ *δY_i* = 0), the covariance between any two mismatched residuals (*i* ≠ *j*) is given by:

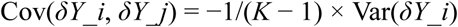

The expected cross-correlation between mismatched conformers is therefore −r_matched/(K − 1), reducing to −1/(K − 1) only for a perfect predictor (r_matched = 1). For our evaluation set of *K* = 5 CpHMD conformers per antibody, this expectation is −r_matched/(K − 1) = −0.9058/4 = −0.226 (the perfect-predictor limit −1/4 = −0.25). The empirical value of −0.2246 confirms that shuffling conformer pairings completely destroys state-specific signals, demonstrating that predictive accuracy strictly requires the true structural pairing.

### Section S7. Evaluation of Explicit Pairwise Conformer-Difference Training Objectives

To test whether conformational sensitivity could be improved beyond absolute-field supervision, we trained an exploratory variant incorporating an auxiliary pairwise conformer-difference loss. This objective explicitly penalized mispredictions of the difference fields (ΔG, ΔE, TΔS) between paired conformers of the same antibody within each training batch, with the weighting factor calibrated from batch loss ratios. When evaluated on the residual benchmark, this contrastive objective yielded no improvement in correlation relative to standard surface-shell supervision. Because geometric masking restricts supervision to the high-variance interfacial region, the network naturally learns local thermodynamic perturbations without needing an explicit differential penalty. The final architecture therefore omits pairwise difference loss terms, avoiding batch-pairing constraints during training while fully preserving conformer-resolved accuracy.

### Section S8. Structural Provenance and Extended Benchmark on 67 Monomeric Proteins

Antibody-trained models were applied without fine-tuning to 67 additional protein structures from the DeepGIST collection, re-simulated and re-analyzed under this work’s protocol and held out of every split. On the supported 1–10 Å shell, shell + support reached Pearson r = 0.8634 ± 0.0069 vs the every-voxel control’s 0.7917 ± 0.0144; seed-paired, the contrast is +0.0717 (7.0×), +0.1164 in R² (7.3×), −0.1001 in nMAE (14.3×), and all 67 structures favor shell + support on all three metrics. Across ref 26’s own splits the model agrees to within 0.007, and the single Fv in their set (1mfa) is the best-predicted of the 67. Each structure contributes one conformer, so this establishes absolute-field transfer only; the conformer-specific result remains an antibody result. A distance-only lookup reaches only r ≈ 0.13 here (worse than predicting bulk), so the shell field is local, not radial, and the control’s 0.79 is earned skill rather than a geometric shortcut.

### Section S9. Confirmatory Held-Out Evaluation

To separate checkpoint selection from final scoring, we retrained the central comparison on an outer antibody-group split: the 109 training antibodies were partitioned into a 97-antibody training group and a disjoint 12-antibody inner-validation group used for checkpoint selection only, while the original 13 farthest-first / 40%-CDR antibodies were held out entirely as a test group informing neither the weights nor checkpoint selection. All model choices were the published configuration used verbatim (architecture, targets, optimizer, learning-rate schedule, training budget, and selection rule); only the data split and checkpoint path changed. The 13 were then scored once per seed, through the same evaluation pipelines used for the absolute field and the conformer-specific residual (CpHMD-centered). Across three independent training seeds per arm (mean ± SD over seeds):

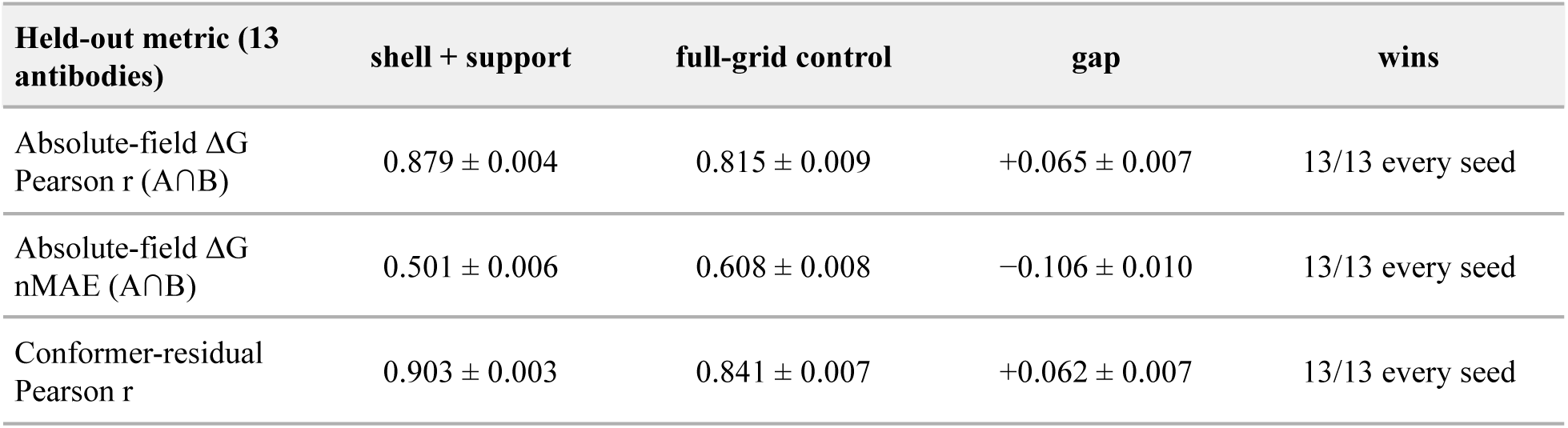

| **Held-out metric (13 antibodies)** | **shell + support** | **full-grid control** | **gap** | **wins** |
|---|---|---|---|---|
| Absolute-field ΔG Pearson r (A∩B) | 0.879 ± 0.004 | 0.815 ± 0.009 | +0.065 ± 0.007 | 13/13 every seed |
| Absolute-field ΔG nMAE (A∩B) | 0.501 ± 0.006 | 0.608 ± 0.008 | −0.106 ± 0.010 | 13/13 every seed |
| Conformer-residual Pearson r | 0.903 ± 0.003 | 0.841 ± 0.007 | +0.062 ± 0.007 | 13/13 every seed |

Both the gaps and the absolute levels reproduce the validation-stage results reported in the main text (gaps +0.067 / −0.10 / +0.061; levels 0.880 / 0.906 for shell + support and 0.813 / 0.845 for the control), confirming that the central comparison does not depend on checkpoint selection having seen the evaluation antibodies. The shell + support model is favored on all 13 antibodies in every seed, on every metric. The conformer-residual gap is stable across both shell definitions (1–5 and 1–10 Å) and both scored-sets, and holds (+0.057) when the GaMD conformers are included. This remains a confirmatory evaluation on existing data, not a from-scratch independent benchmark: the antibodies were visible in aggregate during method development, so only genuinely new antibodies (new MD) would fully remove residual dependence.

### Section S10. Target Definitions and GIST Processing

Version: AmberTools 24, cpptraj V6.24.0 (GPU “gigist” OMP.cuda build). PME-GIST was used (gist gridcntr 0 0 0…gridspacn 0.5 refdens 0.03287 pme, grid centered on the solute at 0.5 Å spacing with per-structure dimensions, bulk reference O density 0.03287 Å⁻³). Bulk reference values: dG/Etot −0.0398; TΔS 0.0.

| **Channel** | **Raw CPPTRAJ source** | **Combination** | **Bulk subtraction** | **Normalization** | **Units** |
|---|---|---|---|---|---|
| ΔG_model | Esw_d, Eww_d, TΔS densities | dE_model − TΔS | none (bulk-referenced field) | per-voxel integrated (×0.125 Å<sup>3</sup>) | kcal/mol per voxel |
| ΔE_model | Esw_d, Eww_d | 0.5·Esw_d + Eww_d | none | per-voxel integrated | kcal/mol per voxel |
| TΔS | TΔStrans_d, TΔSorient_d | sum | none | per-voxel integrated | kcal/mol per voxel |

*Table S-def*.

### Section S11. Reference Reliability and Signal-to-Noise Ratio

Differences between reference maps also contain finite-trajectory sampling error. We bound it three ways. (i) Same-conformer sampling: across four 25-ns trajectory blocks (entropy re-estimated per block), the between-conformer signal exceeds the sampling noise — ΔG ≈ 1.9×, ΔE ≈ 4.0×, TΔS ≈ 1.8× (ΔG/TΔS are conservative lower bounds). (ii) Interpolation: the between-conformer difference is 2.6–3.2× the resampling noise. (iii) Model error is ∼80% proportional to signal (recovering ∼59%), not a signal-independent floor. All three indicate the recovered conformer response is reproducible structure, not noise; the entropy term carries the largest relative noise, consistent with it being the least-reliable target.

### Section S12. Dataset Counts and Exclusions

Of 126 nominal starting Fv structures and 1,260 nominal conformers, 122 antibodies / 1,211 conformers were retained after reference-processing and surface-mask exclusions (109 training + 13 evaluation); 4 antibodies and 49 conformers were excluded.

### Section S13. Computational Efficiency and Inference Timings

Generating conformer-resolved reference fields via traditional methods imposes immense computational costs. For our dataset, the median restrained-solvent molecular dynamics required 7.80 hours per conformer, and the subsequent 64-core CPU GIST analysis required 20.30 hours, totaling 28.10 hours per conformer just for the reference stages (Table S4).

In contrast, predicting these fields via our deep-learning architecture completely bypasses both the restrained-water trajectory generation and the reference GIST calculation. Inference benchmarked approximately 4,600 to 4,971 times faster than the CPU GIST analysis stage alone, depending on the GPU architecture.

This highlights the transformative utility of the framework. Because the geometric shell (A) is derived purely from input coordinates, the model operates independently of the reference-derived support mask (B) during deployment. This enables rapid, routine thermodynamic mapping across vast conformational ensembles that would be computationally prohibitive under standard explicit-solvent pipelines.

---

**Table S1.** Joint multi-task versus dedicated single-target performance. Evaluated on the supported shell (A∩B) across the 13-antibody evaluation partition. Values are mean ± SD across three seeds.

| **Target** | **Joint (C4) r** | **Single-target r** | **Joint − single Δr ± seed SD** | **Survives seed noise** |
|---|---|---|---|---|
| ΔG | 0.8795 | 0.8861 (C6) | −0.0066 ± 0.0045 | no |
| ΔE | 0.8743 | 0.8791 (C7) | −0.0048 ± 0.0089 | no |
| TΔS | 0.8372 | 0.7835 (C8) | +0.0537 ± 0.0599 | no |

**Table S2.** Locally trained surface-shell ablation. Supported-shell ΔG_model correlations and seed-paired contrasts on the antibody evaluation partition; uncertainty is training-seed SD.

| **Locally trained arm** | **Pearson r** |
|---|---|
| Every voxel | 0.8130 ± 0.0134 |
| Every voxel + support | 0.8395 ± 0.0157 |
| Shell | 0.8787 ± 0.0081 |
| Shell + support | 0.8795 ± 0.0054 |
| **Seed-paired contrast** | **Mean difference ± SD** |
| Every voxel → shell | +0.0657 ± 0.0056 |
| **Seed-paired contrast** | **Mean difference ± SD** |
| Every voxel → shell + support | +0.0665 ± 0.0097 |
| Every voxel + support → shell + support | +0.0400 ± 0.0198 |
| Every voxel → every voxel + support | +0.0265 ± 0.0217 |
| Shell → shell + support | +0.0008 ± 0.0042 |

**Table S3.**
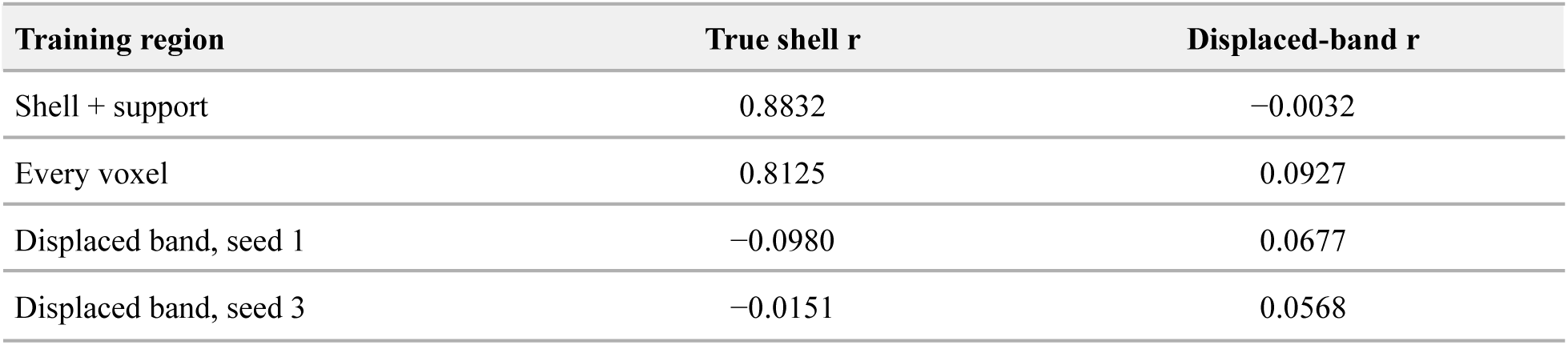
Supervision-placement control. Each region was scored separately over 13 antibodies.

**Table S4.** Reference-stage timings and inference-comparison scope. The inference ratio is relative to the 64-core CPU GIST stage; it is not a complete structure-to-prediction speed-up. Upstream enhanced sampling is excluded.

| **Component** | **Reported time or result** | **Scope** |
|---|---|---|
| MD component | 7.80 h per conformer | Reference label-generation workflow |
| CPU GIST | 20.30 h per conformer | 64 CPU cores |
| MD + CPU GIST | 28.10 h per conformer | Excludes upstream enhanced sampling |
| Inference relative to CPU GIST | Approximately 4,600–4,971-fold faster | Analysis-stage comparison only |

This highlights the transformative utility of the framework. Because the geometric shell (A) is derived purely from input coordinates, the model operates independently of the reference-derived support mask (B) during deployment. This enables rapid, routine thermodynamic mapping across vast conformational ensembles that would be computationally prohibitive under standard explicit-solvent pipelines.

## References

(1) Mondal, S.; Bagchi, B. From Structure and Dynamics to Biomolecular Functions: The Ubiquitous Role of Solvent in Biology. Curr. Opin. Struct. Biol. 2022, 77, 102462. 10.1016/j.sbi.2022.102462

(2) Janin, J. Wet and Dry Interfaces: The Role of Solvent in Protein–Protein and Protein–DNA Recognition. Structure 1999, 7 (12), R277–R279. 10.1016/S0969-2126(00)88333-1

(3) Franks, F.; Eagland, D.; Lumry, R. The Role of Solvent Interactions in Protein Conformation. CRC Crit. Rev. Biochem. 1975, 3 (2), 165–219. 10.3109/10409237509102556

(4) Abel, R.; Young, T.; Farid, R.; Berne, B. J.; Friesner, R. A. Role of the Active-Site Solvent in the Thermodynamics of Factor Xa Ligand Binding. J. Am. Chem. Soc. 2008, 130 (9), 2817–2831. 10.1021/ja0771033

(5) Darby, J. F.; Hopkins, A. P.; Shimizu, S.; Roberts, S. M.; Brannigan, J. A.; Turkenburg, J. P.; Thomas, G. H.; Hubbard, R. E.; Fischer, M. Water Networks Can Determine the Affinity of Ligand Binding to Proteins. J. Am. Chem. Soc. 2019, 141 (40), 15818–15826. 10.1021/jacs.9b06275

(6) Biela, A.; Sielaff, F.; Terwesten, F.; Heine, A.; Steinmetzer, T.; Klebe, G. Ligand Binding Stepwise Disrupts Water Network in Thrombin: Enthalpic and Entropic Changes Reveal Classical Hydrophobic Effect. J. Med. Chem. 2012, 55 (13), 6094–6110. 10.1021/jm300337q

(7) Chong, S.-H.; Ham, S. Distinct Role of Hydration Water in Protein Misfolding and Aggregation Revealed by Fluctuating Thermodynamics Analysis. Acc. Chem. Res. 2015, 48 (4), 956–965. 10.1021/acs.accounts.5b00032

(8) Thirumalai, D.; Reddy, G.; Straub, J. E. Role of Water in Protein Aggregation and Amyloid Polymorphism. Acc. Chem. Res. 2012, 45 (1), 83–92. 10.1021/ar2000869

(9) Chong, S.; Ham, S. Interaction with the Surrounding Water Plays a Key Role in Determining the Aggregation Propensity of Proteins. Angew. Chem. 2014, 126 (15), 4042–4045. 10.1002/ange.201309317

(10) Raybould, M. I. J.; Marks, C.; Krawczyk, K.; Taddese, B.; Nowak, J.; Lewis, A. P.; Bujotzek, A.; Shi, J.; Deane, C. M. Five Computational Developability Guidelines for Therapeutic Antibody Profiling. Proc. Natl. Acad. Sci. 2019, 116 (10), 4025–4030. 10.1073/pnas.1810576116

(11) Chennamsetty, N.; Voynov, V.; Kayser, V.; Helk, B.; Trout, B. L. Design of Therapeutic Proteins with Enhanced Stability. Proc. Natl. Acad. Sci. 2009, 106 (29), 11937–11942. 10.1073/pnas.0904191106

(12) Chen, L.; Cruz, A.; Roe, D. R.; Simmonett, A. C.; Wickstrom, L.; Deng, N.; Kurtzman, T. Thermodynamic Decomposition of Solvation Free Energies with Particle Mesh Ewald and Long-Range Lennard-Jones Interactions in Grid Inhomogeneous Solvation Theory. J. Chem. Theory Comput. 2021, 17 (5), 2714–2724. 10.1021/acs.jctc.0c01185

(13) Huggins, D. J.; Payne, M. C. Assessing the Accuracy of Inhomogeneous Fluid Solvation Theory in Predicting Hydration Free Energies of Simple Solutes. J. Phys. Chem. B 2013, 117 (27), 8232–8244. 10.1021/jp4042233

(14) Kraml, J.; Hofer, F.; Kamenik, A. S.; Waibl, F.; Kahler, U.; Schauperl, M.; Liedl, K. R. Solvation Thermodynamics in Different Solvents: Water–ChloroformPartition Coefficients from Grid Inhomogeneous Solvation Theory. J. Chem. Inf. Model. 2020, 60 (8), 3843–3853. 10.1021/acs.jcim.0c00289

(15) Nakano, M.; Tateishi-Karimata, H.; Tanaka, S.; Tama, F.; Miyashita, O.; Nakano, S.; Sugimoto, N. Thermodynamic Properties of Water Molecules in the Presence of Cosolute Depend on DNA Structure: A Study Using Grid Inhomogeneous Solvation Theory. Nucleic Acids Res. 2015, gkv1133. 10.1093/nar/gkv1133

(16) Waibl, F.; Kraml, J.; Hoerschinger, V. J.; Hofer, F.; Kamenik, A. S.; Fernández-Quintero, M. L.; Liedl, K. R. Grid Inhomogeneous Solvation Theory for Cross-Solvation in Rigid Solvents. J. Chem. Phys. 2022, 156 (20), 204101. 10.1063/5.0087549

(17) Roe, D. R.; Brooks, B. R. MPI-parallelization of the Grid Inhomogeneous Solvation Theory Calculation. J. Comput. Chem. 2024, 45 (10), 633–637. 10.1002/jcc.27278

(18) Nguyen, C. N.; Cruz, A.; Gilson, M. K.; Kurtzman, T. Thermodynamics of Water in an Enzyme ActiveSite: Grid-Based Hydration Analysis of Coagulation Factor Xa. J. Chem. Theory Comput. 2014, 10 (7), 2769–2780. 10.1021/ct401110x

(19) Lazaridis, T. Inhomogeneous Fluid Approach to Solvation Thermodynamics. 1. Theory. J. Phys. Chem. B 1998, 102 (18), 3531–3541. 10.1021/jp9723574

(20) Nguyen, C.; Yamazaki, T.; Kovalenko, A.; Case, D. A.; Gilson, M. K.; Kurtzman, T.; Luchko, T. A Molecular Reconstruction Approach to Site-Based 3D-RISM and Comparison to GIST Hydration Thermodynamic Maps in an Enzyme Active Site. PLOS ONE 2019, 14 (7), e0219473. 10.1371/journal.pone.0219473

(21) Ramsey, S.; Nguyen, C.; Salomon-Ferrer, R.; Walker, R. C.; Gilson, M. K.; Kurtzman, T. Solvation Thermodynamic Mapping of Molecular Surfaces in AmberTools: GIST. J. Comput. Chem. 2016, 37 (21), 2029–2037. 10.1002/jcc.24417

(22) Kraml, J.; Kamenik, A. S.; Waibl, F.; Schauperl, M.; Liedl, K. R. Solvation Free Energy as a Measure of Hydrophobicity:Application to Serine Protease Binding Interfaces. J. Chem. Theory Comput. 2019, 15 (11), 5872–5882. 10.1021/acs.jctc.9b00742

(23) Ghanbarpour, A.; Mahmoud, A. H.; Lill, M. A. Instantaneous Generation of Protein Hydration Properties from Static Structures. Commun. Chem. 2020, 3 (1), 188. 10.1038/s42004-020-00435-5

(24) Park, S.; Seok, C. GalaxyWater-CNN: Prediction of Water Positions on the Protein Structure by a 3D-Convolutional Neural Network. J. Chem. Inf. Model. 2022, 62 (13), 3157–3168. 10.1021/acs.jcim.2c00306

(25) Zamanos, A.; Ioannakis, G.; Emiris, I. Z. HydraProt: A New Deep Learning Tool for Fast and Accurate Prediction of Water Molecule Positions for Protein Structures. J. Chem. Inf. Model. 2024, 64 (7), 2594–2611. 10.1021/acs.jcim.3c01559

(26) Fukushima, Y.; Yoshidome, T. Deep GIST: Deep Learning Models for Predicting the Distribution of Hydration Thermodynamics around Proteins. J. Chem. Inf. Model. 2026, 66 (3), 1429–1444. 10.1021/acs.jcim.5c02389

(27) Cheng, Y.-K.; Rossky, P. J. Surface Topography Dependence of Biomolecular Hydrophobic Hydration. Nature 1998, 392 (6677), 696–699. 10.1038/33653

(28) Park, E.; Izadi, S. Molecular Surface Descriptors to Predict Antibody Developability: Sensitivity to Parameters, Structure Models, and Conformational Sampling. mAbs 2024, 16 (1), 2362788. 10.1080/19420862.2024.2362788

(29) Waibl, F.; Fernández-Quintero, M. L.; Kamenik, A. S.; Kraml, J.; Hofer, F.; Kettenberger, H.; Georges, G.; Liedl, K. R. Conformational Ensembles of Antibodies Determine Their Hydrophobicity. Biophys. J. 2021, 120 (1), 143–157. 10.1016/j.bpj.2020.11.010

(30) Saio, T.; Guan, X.; Rossi, P.; Economou, A.; Kalodimos, C. G. Structural Basis for Protein Antiaggregation Activity of the Trigger Factor Chaperone. Science 2014, 344 (6184), 1250494. 10.1126/science.1250494

(31) Liu, Y.-K.; Wu, X.; Hadisurya, M.; Li, L.; Kaimakliotis, H.; Iliuk, A.; Tao, W. A. One-Pot Analytical Pipeline for Efficient and Sensitive Proteomic Analysis of Extracellular Vesicles. J. Proteome Res. 2023, 22 (10), 3301–3310. 10.1021/acs.jproteome.3c00361

(32) Jain, T.; Sun, T.; Durand, S.; Hall, A.; Houston, N. R.; Nett, J. H.; Sharkey, B.; Bobrowicz, B.; Caffry, I.; Yu, Y.; Cao, Y.; Lynaugh, H.; Brown, M.; Baruah, H.; Gray, L. T.; Krauland, E. M.; Xu, Y.; Vásquez, M.; Wittrup, K. D. Biophysical Properties of the Clinical-Stage Antibody Landscape. Proc. Natl. Acad. Sci. 2017, 114 (5), 944–949. 10.1073/pnas.1616408114

(33) Miao, Y.; Feher, V. A.; McCammon, J. A. Gaussian Accelerated Molecular Dynamics: UnconstrainedEnhanced Sampling and Free Energy Calculation. J. Chem. Theory Comput. 2015, 11 (8), 3584–3595. 10.1021/acs.jctc.5b00436

(34) Maier, J. A.; Martinez, C.; Kasavajhala, K.; Wickstrom, L.; Hauser, K. E.; Simmerling, C. ff14SB: Improving the Accuracy of Protein Side Chain and Backbone Parameters from ff99SB. J. Chem. Theory Comput. 2015, 11 (8), 3696–3713. 10.1021/acs.jctc.5b00255

(35) Jorgensen, W. L.; Chandrasekhar, J.; Madura, J. D.; Impey, R. W.; Klein, M. L. Comparison of Simple Potential Functions for Simulating Liquid Water. J. Chem. Phys. 1983, 79 (2), 926–935. 10.1063/1.445869

(36) Roe, D. R.; Cheatham, T. E. PTRAJ and CPPTRAJ: Software for Processing and Analysis of Molecular Dynamics Trajectory Data. J. Chem. Theory Comput. 2013, 9 (7), 3084–3095. 10.1021/ct400341p

(37) Decherchi, S.; Rocchia, W. A General and Robust Ray-Casting-Based Algorithm for Triangulating Surfaces at the Nanoscale. PLoS ONE 2013, 8 (4), e59744. 10.1371/journal.pone.0059744

(38) Bondi, A. Van Der Waals Volumes and Radii. J. Phys. Chem. 1964, 68 (3), 441–451. 10.1021/j100785a001

(39) Cipolla, R.; Gal, Y.; Kendall, A. Multi-Task Learning Using Uncertainty to Weigh Losses for Scene Geometry and Semantics. In 2018 IEEE/CVF Conference on Computer Vision and Pattern Recognition; IEEE: Salt Lake City, UT, USA, 2018; pp 7482–7491. 10.1109/CVPR.2018.00781

(40) Kabsch, W. A Solution for the Best Rotation to Relate Two Sets of Vectors. Acta Crystallogr. Sect. A 1976, 32 (5), 922–923. 10.1107/S0567739476001873

(41) Gainza, P.; Sverrisson, F.; Monti, F.; Rodolà, E.; Boscaini, D.; Bronstein, M. M.; Correia, B. E. Deciphering Interaction Fingerprints from Protein Molecular Surfaces Using Geometric Deep Learning. Nat. Methods 2020, 17 (2), 184–192. 10.1038/s41592-019-0666-6

42. (42) Sverrisson, F.; Feydy, J.; Correia, B. E.; Bronstein, M. M. Fast End-to-End Learning on Protein Surfaces. In 2021 IEEE/CVF Conference on Computer Vision and Pattern Recognition (CVPR); IEEE: Nashville, TN, USA, 2021; pp 15267–15276. 10.1109/CVPR46437.2021.01502

(43) Kawama, K.; Fukushima, Y.; Ikeguchi, M.; Ohta, M.; Yoshidome, T. Gr Predictor: A Deep Learning Model for Predicting the Hydration Structures around Proteins. J. Chem. Inf. Model. 2022, 62 (18), 4460–4473. 10.1021/acs.jcim.2c00987

(44) Fernández-Quintero, M. L.; Georges, G.; Varga, J. M.; Liedl, K. R. Ensembles in Solution as a New Paradigm for Antibody Structure Prediction and Design. mAbs 2021, 13 (1), 1923122. 10.1080/19420862.2021.1923122

(45) Fernández-Quintero, M. L.; Kroell, K. B.; Bacher, L. M.; Loeffler, J. R.; Quoika, P. K.; Georges, G.; Bujotzek, A.; Kettenberger, H.; Liedl, K. R. Germline-Dependent Antibody Paratope States and Pairing Specific VH-VL Interface Dynamics. Front. Immunol. 2021, 12, 675655. 10.3389/fimmu.2021.675655

(46) Nguyen, C. N.; Kurtzman Young, T.; Gilson, M. K. Grid Inhomogeneous Solvation Theory: Hydration Structure and Thermodynamics of the Miniature Receptor Cucurbit[7]Uril. J. Chem. Phys. 2012, 137 (4), 044101. 10.1063/1.4733951

(47) Gilson, M. K.; Kurtzman, T. The Free Energy Density of a Fluid and Its Role in Solvation and Binding. October 25, 2023. 10.26434/chemrxiv-2023-xghmd-v2

(48) Carter, H.; Cruz, J.; Ramsey, S.; Kurtzman, T. Flexi-GIST: Solvation Thermodynamic Decomposition and Mapping for Flexible Molecules. May 22, 2026. 10.26434/chemrxiv.15003769/v1

(49) Balius, T. E.; Fischer, M.; Stein, R. M.; Adler, T. B.; Nguyen, C. N.; Cruz, A.; Gilson, M. K.; Kurtzman, T.; Shoichet, B. K. Testing Inhomogeneous Solvation Theory in Structure-Based Ligand Discovery. Proc. Natl. Acad. Sci. 2017, 114 (33). 10.1073/pnas.1703287114

(50) Kingsbury, J. S.; Saini, A.; Auclair, S. M.; Fu, L.; Lantz, M. M.; Halloran, K. T.; Calero-Rubio, C.; Schwenger, W.; Airiau, C. Y.; Zhang, J.; Gokarn, Y. R. A Single Molecular Descriptor to Predict Solution Behavior of Therapeutic Antibodies. Sci. Adv. 2020, 6 (32), eabb0372. 10.1126/sciadv.abb0372

